# Face neurons resist optogenetic perturbation while processing faces

**DOI:** 10.64898/2026.12.22.776082

**Authors:** Behnam Karami, Reza Azadi, Alvin X. Dinh, Caspar M. Schwiedrzik, Arash Afraz

## Abstract

Neurons in parts of macaque inferotemporal (IT) cortex respond selectively to faces. Is their activity determined only by the input filtered through upstream processing stages, or is it also shaped by recurrent interactions among IT neurons? Because visual responses alone cannot separate these two accounts, we tested them by perturbing the neurons directly while the monkeys viewed different images. We optogenetically stimulated and simultaneously recorded neurons in face selective regions and in a control region outside them. Neurons in face selective regions resisted perturbation: optogenetic modulation (perturbability) was lower during face than nonface viewing, as a recurrent mechanism predicts. This effect was absent in the control region. This lower perturbability emerged within milliseconds, indicating that the recurrent interactions originate locally within IT rather than between areas. Finally, at the population level, the network mainly absorbed the face perturbation along the visual manifold and partly redirected it into orthogonal dimensions, keeping the face representation relatively stable along the dimensions that carry it. Without ruling out a contribution of feedforward filtering, our results point to local network dynamics that maintain the current neural state even under perturbation.

## Introduction

Throughout the history of vision science, two competing computational motifs have emerged to explain vision. According to one motif, each layer of visual processing, from the retina to high-level visual cortex, acts as a filter. Accumulation of these filters in multiple stages warps the visual space and turns it into an easily separable space for object categorization and identification at the latest processing stage^1–4^. This motif, let’s call it “stack of filters” is the basis for most of the current models of vision including the ones used in state-of-the-art artificial intelligence platforms. Based on the most extreme reading of this view, the state of a high-level visual neuron is solely determined by the state of the input signal, as transformed by the multiple upstream filters. Alternatively, a recurrent motif of visual processing implies that the state of visual neurons, particularly at high levels of processing, is determined not only by the external stimulus, but also by internal recurrent dynamics that operate on the feedforward input to produce visual perception. We refer to this motif as the “recurrence engine” here. Even though these two motifs are not mutually exclusive, to develop a mechanistic theory of vision we need to know where the visual system stands in their trade-off: is the state of visual neurons set by their feedforward input alone, or do recurrent interactions among them also shape it? This is difficult to infer from visual responses alone, since both motifs can produce the same response to a given image. Perturbing the neurons directly while the visual input stays the same, however, can tell the two apart. Here, we perturbed neural activity in the inferior temporal (IT) cortex of macaque monkeys, the highest stage of visual processing in the ventral stream of primates^5,6^ and asked whether the effect of the perturbation depends on the image being viewed.

The two motifs make different predictions about the consequences of locally perturbing IT neurons. In the stack of filters motif, activity flows in one direction, from upstream to downstream neurons. Perturbing IT neurons therefore affects the neurons downstream of them, but nothing acts back on the perturbed neurons themselves. Thus, the perturbation induced change in neural activity should not differ across representational states, that is, across the neurons’ responses to different stimuli. In the recurrence engine motif, by contrast, the local network maintains its current representation through internal, recurrent interactions. A perturbation propagates through the network and evokes a recurrent response that acts back on the perturbed neurons. This response depends on the current stimulus (Fig. 1A). The more critical the stimulated neurons are for representing that stimulus, the more strongly the network holds their activity in place, and the less permissive it is to perturbation.

**Figure 1.**
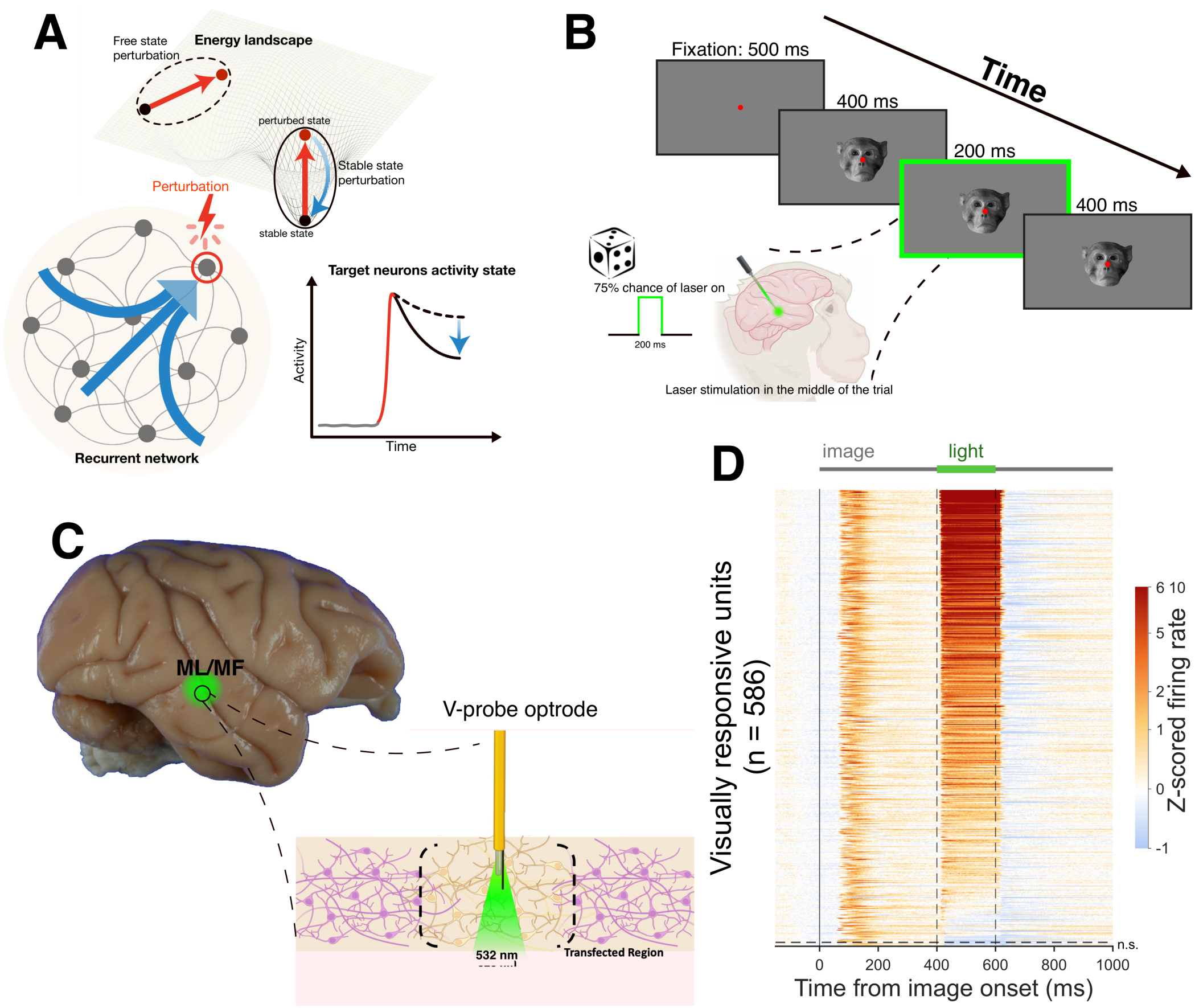
Optogenetic Perturbation of Face Selective Populations in Macaque IT Cortex. **(A)** Framework. Neurons in IT interact through recurrent connections, and optogenetic drive (red stimulation sign) delivered to a subset of them (in red circle) interacts with this ongoing process. When the perturbation arrives while the network occupies a stable, low energy state set by the visual input, the rest of the population responds in the opposite direction (blue arrows) and pulls the activity back toward that state, so the evoked response is attenuated during stimulation (change from dashed to solid black activity trace). When it arrives in a free state (dashed circle), no such counteracting response follows and the perturbed neurons are displaced with little resistance, so the response is sustained (dashed activity trace). **(B)** Paradigm. Monkeys acquired fixation for 500 ms, after which 1000 ms trials were presented continuously while fixation was held. On 75% of trials, green light was delivered through an optic fiber from 400 to 600 ms after trial onset at one of three powers, chosen at random. **(C)** Virus was injected into the face patches (putative ML/MF), in the left hemisphere of monkey N and the right hemisphere of monkey G, and recordings were made with a custom V-probe optrode in which a tapered fiber is aligned to a 24 channel linear array, so that the illuminated transfected column is positioned in front of the recording contacts. **(D)** Raster plot of every visually responsive unit (n = 586), inside and outside the face patch, across all trials with light, pooling images and the three powers, z scored to each unit’s own baseline. Units that passed the optogenetic responsiveness test are shown above those that did not (dashed line; n.s.), and within each group units are sorted by their optogenetic modulation. The color scale is compressed with an inverse hyperbolic sine and saturated at z = 10.

Importantly, both predictions concern the perturbed neurons themselves. Testing them therefore requires a precise, real time readout of the perturbation effect on the stimulated neurons, as local circuits in IT operate on short timescales^2,7^. Such a readout is often missing in classic experiments using electrical stimulation, due to the physical challenges of recording during stimulation. Optogenetics overcomes this by allowing precise modulation of neurons with light yet permitting real time artifact free recording during stimulation^8–11^. We therefore transduced IT neurons with an excitatory optogenetic construct and studied how IT neurons respond to external perturbation in different stimulus states.

To directly test how local information representation interacts with stimulation, we targeted face selective regions in two macaque monkeys, where prior work has established a specific role in processing of faces^11–14^. This allowed us to place the same neurons in a preferred (face) or nonpreferred (nonface) representational state within a single session, with a site outside these regions as a control. We then asked whether the amount of optogenetic modulation, hereafter referred to as *perturbability*, depends on the region and on the image the monkey was viewing.

We find that neurons in face selective regions are harder to perturb when the monkey views face than when it views nonface stimuli, an effect that was not observed outside these regions. This difference in perturbability arises almost immediately (∼2 ms) after stimulation onset, indicating local IT network interactions rather than long range feedback. Moreover, perturbability depends on the face versus nonface response properties of the stimulated population: the more face selective and homogeneous the population, the more strongly it resists perturbation. At the population level, the network mainly attenuates the optogenetically induced displacement of face representations along the visual manifold and, to a lesser extent, deflects it toward the orthogonal subspace. These results were reproduced by a recurrent neural network (RNN) model trained to hold face representations with high specificity, but not by feedforward models.

## Results

### Neurons in face selective regions resist perturbation during face viewing

We first asked whether optogenetically induced modulation of IT neurons depends on the image the network is concurrently processing. To test this, we targeted face selective regions (putative ML/MF) in two macaque monkeys (N and G; Fig. 1C). For brevity, these regions are referred to as face patches in the figures. Neurons in these regions respond more strongly to faces than to other stimuli ^12,15^. Presenting face and nonface images therefore allowed us to place the same neurons in a preferred (face) or nonpreferred (nonface) representational state. We located these regions based on anatomical landmarks ^16^ and injected them with an excitatory optogenetic construct. We later confirmed their face selectivity with established electrophysiological measures ^17^ (median face d′ = 0.30 and 0.60 in monkeys N and G, respectively; Supplementary Fig. 1). As a control, we also injected one region outside the face selective regions in monkey N (median face d′ = −0.04). After confirming transduction and responsiveness to light (see Methods), we stimulated the transduced neurons and simultaneously recorded their activity using custom made Vprobe optrodes.

The monkeys held fixation on a central point while visual stimuli were presented at the center of the screen (Fig. 1B). In each trial, an image was displayed for 1000 ms, followed by a 200 ms intertrial interval. The image set consisted of ten images of different categories, three of which were faces. It also included a “no image” condition (∼23% of trials), in which the monkeys viewed only the uniform gray background with the fixation point, identical to the intertrial interval. In 75% of the trials, randomly selected, a 200 ms optogenetic pulse was delivered halfway through the image presentation (400 to 600 ms following trial onset) at one of three power levels (see Methods). No optogenetic stimulation took place in the remaining 25% of the trials.

Light delivered through the optrode modulated a large fraction of visually responsive units. Of 586 visually responsive units, 581 responded to light at one or more powers (Fig. 1D), and their modulation was confined to the stimulation window. These units formed the population for all subsequent analyses.

For each unit, we obtained peristimulus time histograms (PSTHs) of spike rate for each condition (two example PSTHs are provided in Fig. 2A). We then computed the optogenetically induced modulation for each visual stimulus condition. This was the average spike rate during the optogenetic window (400 to 600 ms) in trials with optogenetic stimulation, minus the same value in trials without optogenetic stimulation. To determine how image presentation interacts with optogenetic modulation, we then computed a perturbability index (*PI*) for each image:

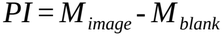

**Figure 2.**
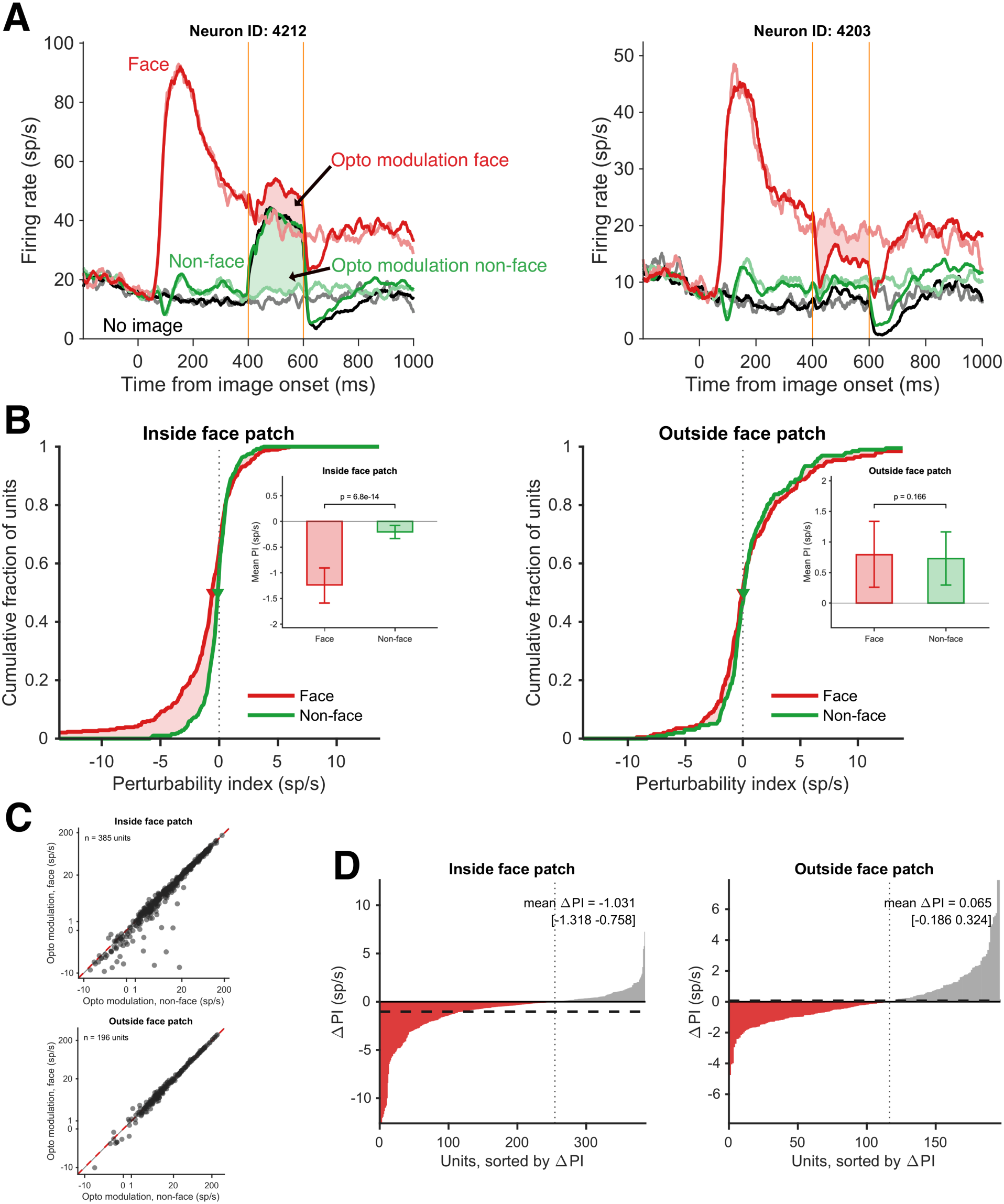
Lower Perturbability for Faces inside but Not outside the Face Patch. **(A)** Two example units inside the face patch. Mean firing rate on face (red), nonface (green) and no image (black) trials, shown separately for trials with and without light. Orange lines mark light onset and offset. The shaded area between the two traces of a given color over the stimulation window is that category’s optogenetic modulation, the quantity entering the perturbability index. In unit 4212 light drives the response less on face trials than on nonface and no image trials. Surprisingly, in unit 4203, light stimulation causes a suppression only during face trials, meaning that interaction of optogenetic drive with face activates an inhibitory response in the network, an effect absent in the other trial conditions. **(B)** Cumulative distribution of the perturbability index across units, for face (red) and nonface (green), inside the face patch (left) and outside it (right). Arrows mark the medians. Insets, mean perturbability index for each category with its bootstrap confidence interval. Face has a more negative tail than nonface in the population of neurons recorded inside the face patch but not outside it. **(C)** Optogenetic modulation on face trials against nonface trials for every unit, inside the face patch (top, n = 385) and outside it (bottom, n = 196). The red line is identity. Inside the patch most units fall below it, meaning light moved their rate less on face trials. **(D)** ΔPI of every unit, sorted, inside the face patch (left) and outside it (right). Units with negative ΔPI are red and those with positive ΔPI gray; the dashed line is the population mean, given with its bootstrap confidence interval. The negative shift is present inside the patch and absent outside it.

where *M _image_* is the optogenetic modulation during image presentation and *M _blank_* is the optogenetic modulation in the absence of an image.

Only units that were both visually responsive and significantly modulated by optogenetic stimulation were included in this analysis (n = 385 and 196 units inside and outside face selective regions, respectively; see Methods).

We computed PIs separately for face and nonface stimuli. We reasoned that if the local network modulates the perturbation according to its representational state, face and nonface PIs should differ inside face selective regions but not outside them. Inside face selective regions, face PI was significantly lower than nonface PI (median PI_face_ vs. PI_nonace_: −0.59 vs. −0.09 sp/s in monkey N, n = 236 units, p = 4.0 × 10⁻¹¹; −0.64 vs. −0.14 sp/s in monkey G, n = 149 units, p = 5.1 × 10⁻⁵; Wilcoxon signed rank test; Fig. 2B,C and Supplementary Fig. 2). In some units, stimulation on top of face stimuli even caused a suppression of the response (Fig. 2A, right). This was also demonstrated by the difference in PI between face and nonface stimuli, i.e., ΔPI = PI_face_ − PI_nonace_, which was negative on average (mean ΔPI = −1.03 sp/s, 95% bootstrap CI [−1.33, −0.76], n = 385 units, Wilcoxon signed rank test, p = 6.8 × 10⁻¹⁴; Fig. 2D left). In contrast, outside face selective regions, face and nonface PIs were not significantly different (mean ΔPI = 0.06 sp/s, 95% bootstrap CI [−0.19, 0.33], n = 196 units, p = 0.17; Fig. 2D right), and ΔPI inside face selective regions was significantly lower than outside them (Wilcoxon rank sum test, p = 0.0013). These results show that neurons in face selective regions are harder to perturb while the monkey views faces. This suggests that a distinct mechanism may operate within face patches while they are concurrently engaged in face processing.

### Reduced perturbability for faces is not due to response saturation

Could the lower perturbability for faces simply result from a ceiling in neural firing? Neurons are thought to operate within a sigmoid regime, in which responses saturate as the firing rate approaches its maximum ^18,19^. Under this regime, the higher the firing rate of a neuron at the time of stimulation, the less headroom remains to its ceiling, and the smaller the modulation that optogenetic excitation can induce. Since neurons in face selective regions respond more strongly to faces than to nonfaces, this account would predict lower perturbability for faces without any contribution from the local network.

Several observations make this account unlikely. Face selective neurons responded substantially more strongly to faces than to nonfaces during the transient phase of the visual response (50 to 250 ms after image onset; face vs. nonface: 13.39 ± 0.68 vs. 7.05 ± 0.33 sp/s, mean ± SEM, n = 385 units, Wilcoxon signed rank test, p = 2.3 × 10⁻⁵⁷; Fig. 3A left). However, this difference largely diminished during the optogenetic window (400 to 600 ms; face vs. nonface: 6.91 ± 0.39 vs. 5.17 ± 0.26 sp/s, p = 1.1 × 10⁻³⁴; reduction of the face minus nonface difference from 6.34 to 1.74 sp/s, p = 3.2 × 10⁻⁵⁶; Fig. 3A right). It is therefore unlikely that the remaining small difference in firing rate brings neurons closer to their ceiling for faces than for nonfaces, to the extent that it would cause a significant difference in perturbability. Nevertheless, we performed a series of independent analyses to rule out this remaining possibility.

**Figure 3.**
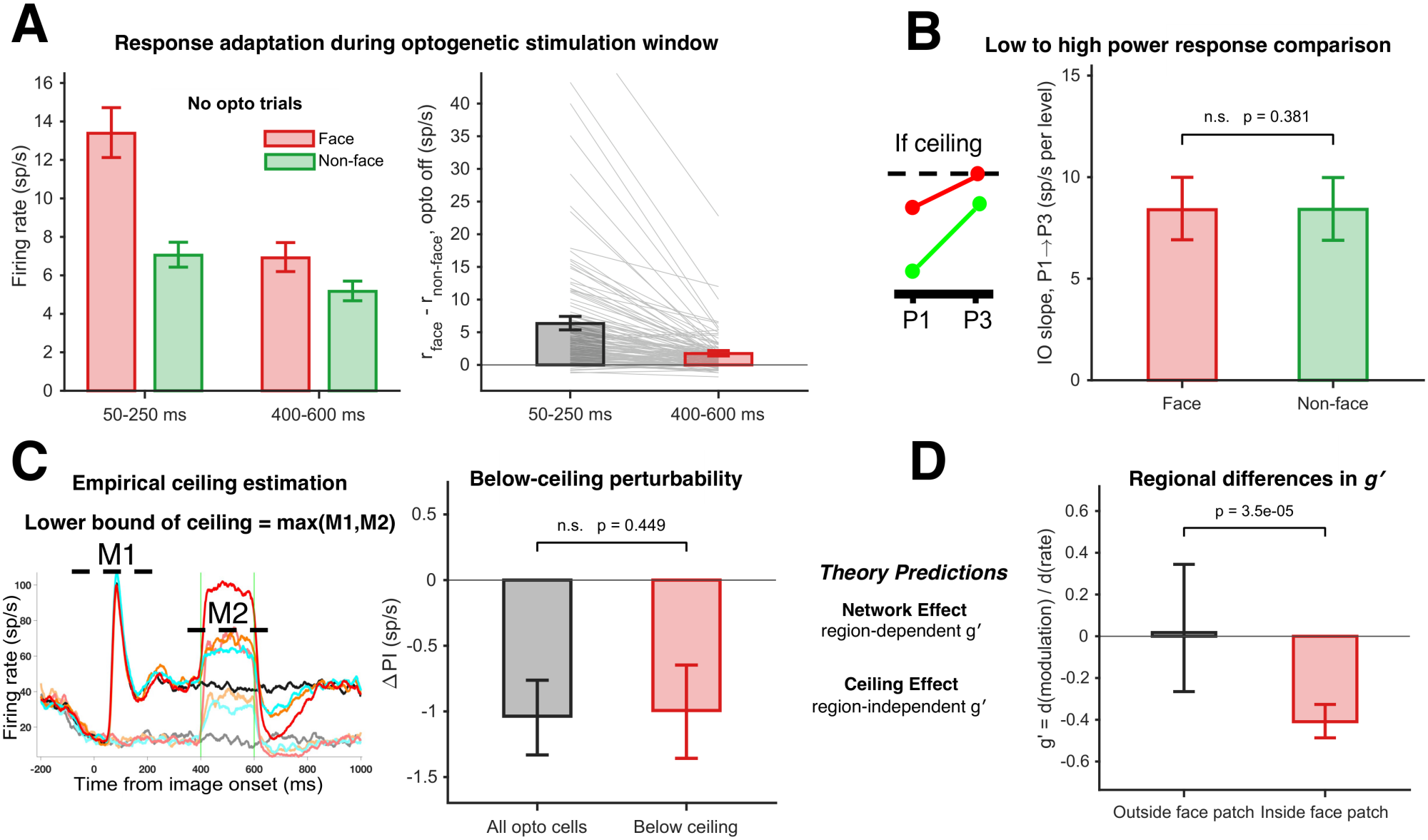
Lower Perturbability for Faces Is Not Explained by a Firing Rate Ceiling. **(A)** Response adaptation during the optogenetic stimulation window. Left, mean firing rate on trials without light for face (red) and nonface (green), in the visual window (50 to 250 ms) and in the stimulation window (400 to 600 ms). Right, the difference between face and nonface rates without light for each unit in the two windows, with gray lines connecting the same unit. The face advantage in firing rate has largely adapted away by the time light arrives, making it less likely that the higher one hits the ceiling while the other does not. **(B)** Low to high power response comparison. Left, the prediction: if the face response sat nearer a ceiling, its input output slope from the lowest to the highest power would be shallower than for nonface. Right, the measured slope for each category, expressed in each unit’s own direction of modulation. The two slopes do not differ. **(C)** Empirical ceiling estimation and below ceiling perturbability. Left, for each unit the lower bound of the ceiling is the larger of its best visual response without light (M1) and its response to the blank screen at the highest power (M2), that is, a rate the unit was demonstrably able to reach. Right, ΔPI computed from all unit and power combinations and from only those whose driven rate stayed below this ceiling. Discarding the combinations that exceeded the ceiling leaves ΔPI unchanged. **(D)** Regional differences in g′, the slope of the regression of optogenetic modulation on firing rate without light, taken across all visual conditions and included powers. A ceiling, which is a physiological property of the neuron, acts on the driven rate alone and therefore predicts the same g′ inside and outside the face patch, whereas a network effect predicts a region dependent g′. g′ is more negative inside the patch.

First, we compared the increase in optogenetic modulation from low to high stimulation power between face and nonface conditions. We reasoned that if neurons were approaching their ceiling due to their higher response to faces, they would be more likely to do so at high than at low stimulation power. This predicts a significantly lower slope for faces than for nonfaces. However, the slopes did not differ between face and nonface conditions (8.40 ± 0.77 vs. 8.41 ± 0.79 sp/s per power level, n = 385 units, p = 0.38; Fig. 3B).

Second, we computed an empirical lower bound of the ceiling for each unit. For this, we computed the maximum firing rate during the transient phase of the visual response (50 to 250 ms; visual max; M1 in Fig. 3C left) and the maximum firing rate induced by optogenetic stimulation in the no image condition (opto max; M2 in Fig. 3C left). Since the neuron is known to reach these values, the larger of the two provides a lower bound of its ceiling. We then excluded all perturbation conditions surpassing this level. Despite this strict exclusion criterion, the lower perturbability for faces remained unaffected (ΔPI below ceiling vs. all conditions: −0.99 ± 0.18 vs. −1.04 ± 0.15 sp/s, n = 384 units, p = 0.449; ΔPI below ceiling vs. zero, p = 2.5 × 10⁻¹⁰; Fig. 3C right).

Third, we reasoned that a ceiling is a general physiological property of neurons rather than a property of a specific region. If our effect were attributable to a ceiling, higher firing at the time of stimulation should result in smaller modulation, irrespective of where the neurons are recorded. To test this, we computed g′, the change in optogenetic modulation relative to the change in firing rate at the time of stimulation (see Methods). Under the ceiling account, g′ should be similar inside and outside face selective regions. Instead, g′ was around zero outside face selective regions (mean g′ = 0.02 ± 0.16, 95% bootstrap CI [−0.28, 0.34], n = 196 units; Fig. 3D), whereas it was negative inside them (−0.41 ± 0.04, 95% bootstrap CI [−0.49, −0.33], n = 385 units, p = 5.8 × 10⁻³¹), and the two differed significantly (Wilcoxon rank sum test, p = 3.5 × 10⁻⁵; Fig. 3D). This indicates that the dependence of perturbability on firing rate is a property of the network within face selective regions, rather than a general property of neurons that can be observed everywhere.

Together, these results show that the lower perturbability for faces inside face selective regions cannot be explained by a ceiling in neural firing.

### The perturbability effect arises locally within IT cortex

So far, we have shown that neural responses to faces are less perturbable than nonface responses inside face selective regions, and that this effect cannot be explained by a ceiling effect in neural firing. This points to a suppression mechanism operating within the neural circuits engaged in face processing. Next, we asked where this suppression originates. One possibility is that it arises from areas downstream of IT cortex, such as prefrontal areas, which read out information from IT and respond to its alterations via feedback projections (Fig. 4A right). Alternatively, the suppression may be implemented locally by neighboring neurons within the same IT circuit (Fig. 4A left). These two possibilities make different predictions for the timing of the effect. A long range signal, for example feedback from downstream areas, requires at least ten to twenty millisecond to return to IT cortex ^20,21^, and should therefore emerge with a delay after the onset of optogenetic modulation. In contrast, a local mechanism predicts a delay of only a few milliseconds, the time needed to cross the illuminated volume at horizontal conduction velocities of 0.1 to 0.5 m/s ^22–24^.

**Figure 4.**
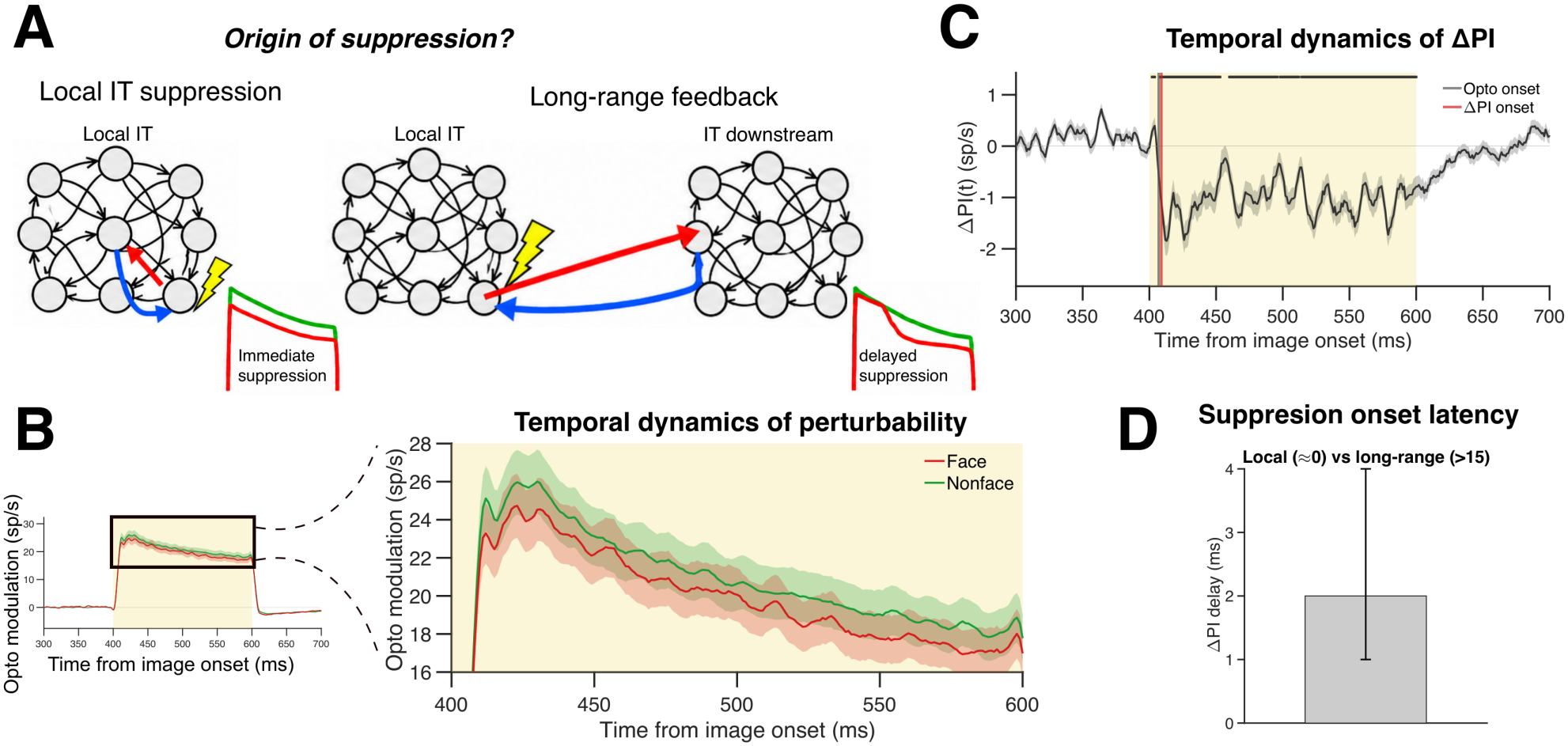
The Perturbability Difference Arises without Delay, Consistent with a Local Origin. **(A)** Origin of suppression. Two accounts of where the stronger suppression on face trials comes from. Left, local IT suppression: optogenetic drive excites the local population (red) and recruits inhibition within the same circuit (blue), so the face and nonface traces separate as soon as light arrives. Right, long range feedback: the drive propagates to a downstream region (red), which returns suppression to IT (blue), adding conduction and synaptic delays, so the separation appears later. **(B)** Temporal dynamics of perturbability. Left, population optogenetic modulation across the whole trial, with the stimulation window boxed. Right, the same traces within that window for face (red) and nonface (green), averaged across units inside the face patch with standard errors in shading. The face trace lies below the nonface trace from the start of the window. **(C)** Temporal dynamics of ΔPI. Population ΔPI(t), the face trace minus the nonface trace. The gray line marks light onset and the red line the onset of ΔPI, taken as the first time the signal reaches half its peak and stays there for three consecutive milliseconds. The two coincide. **(D)** Suppression onset latency. Delay of the ΔPI onset relative to the onset of the overall optogenetic modulation, with its bootstrap confidence interval across units. A local mechanism predicts a delay near zero, whereas a long range loop requires more than roughly 15 ms. The measured delay is near zero, making long-range feedback unlikely to account for the early perturbability effect.

To separate these two possibilities, we computed the time course of optogenetic modulation for face and nonface conditions separately (Fig. 4B). At each time point, this was the difference in spike rate between trials with and without optogenetic stimulation. From these, we derived the time course of the overall optogenetic modulation (the average of face and nonface modulation) and of the perturbability effect, ΔPI(t), as the difference between face and nonface modulation (Fig. 4C). Since the no image term cancels in this difference, ΔPI(t) is the time-resolved counterpart of ΔPI. We then defined the onset of each signal as the first time point after stimulation onset at which it reached half of its peak within the stimulation window (half maximum; see Methods). Finally, we computed the onset latency of the perturbability effect relative to that of the optogenetic modulation.

Inside face selective regions, the difference between face and nonface modulation emerged immediately after stimulation onset, persisted throughout the stimulation window, and returned to baseline after light offset (Fig. 4B,C). The onset of ΔPI(t) lagged the onset of optogenetic modulation by only ∼2 ms (95% bootstrap CI [1, 4] ms; Fig. 4D), well below the latency expected for feedback from downstream areas. Consistently, face and nonface modulation became significantly different shortly after stimulation onset (Wilcoxon signed rank test per 1 ms bin, n = 385 units; first sustained significant bin 2 ms after light onset, p = 0.021; 187 of 201 bins significant at FDR q < 0.05; Fig. 4C). These results indicate that a local suppression mechanism within IT circuits is more likely than long range feedback to explain the lower perturbability for faces.

### The composition of the local population predicts its perturbability

Thus far, we have demonstrated that the perturbability of IT neurons depends both on the image presented to the monkey and on the region from which the neurons are recorded. We have also shown that the lower perturbability for faces arises locally within IT circuits. Next, we asked whether a property of the local population that is concurrently stimulated and recorded could explain these findings.

To quantify the properties of the local population, we constructed a two-dimensional space of face and nonface responses (Fig. 5A). In each recording session, every visually responsive neuron was represented as a vector in this space, based on its average response to face and nonface stimuli (70 to 250 ms after image onset, in trials without optogenetic stimulation). The angle of each vector from the diagonal reflects the preference of the neuron. The closer the vector is to the diagonal, the more similar the responsiveness of the neuron to faces and nonfaces. Based on the distribution of these angles, we defined two population properties for each session: faceness and response homogeneity. Faceness was defined as the median angular deviation of the vectors from the diagonal toward the face axis. The larger the value, the stronger the overall face preference of the recorded population. Homogeneity quantified how alike the neurons were in their preference for faces versus nonfaces. It was defined as the negative of the Qn scale estimator of the angular deviations ^25^ (see Methods), such that larger values indicate a more homogeneous population.

**Figure 5.**
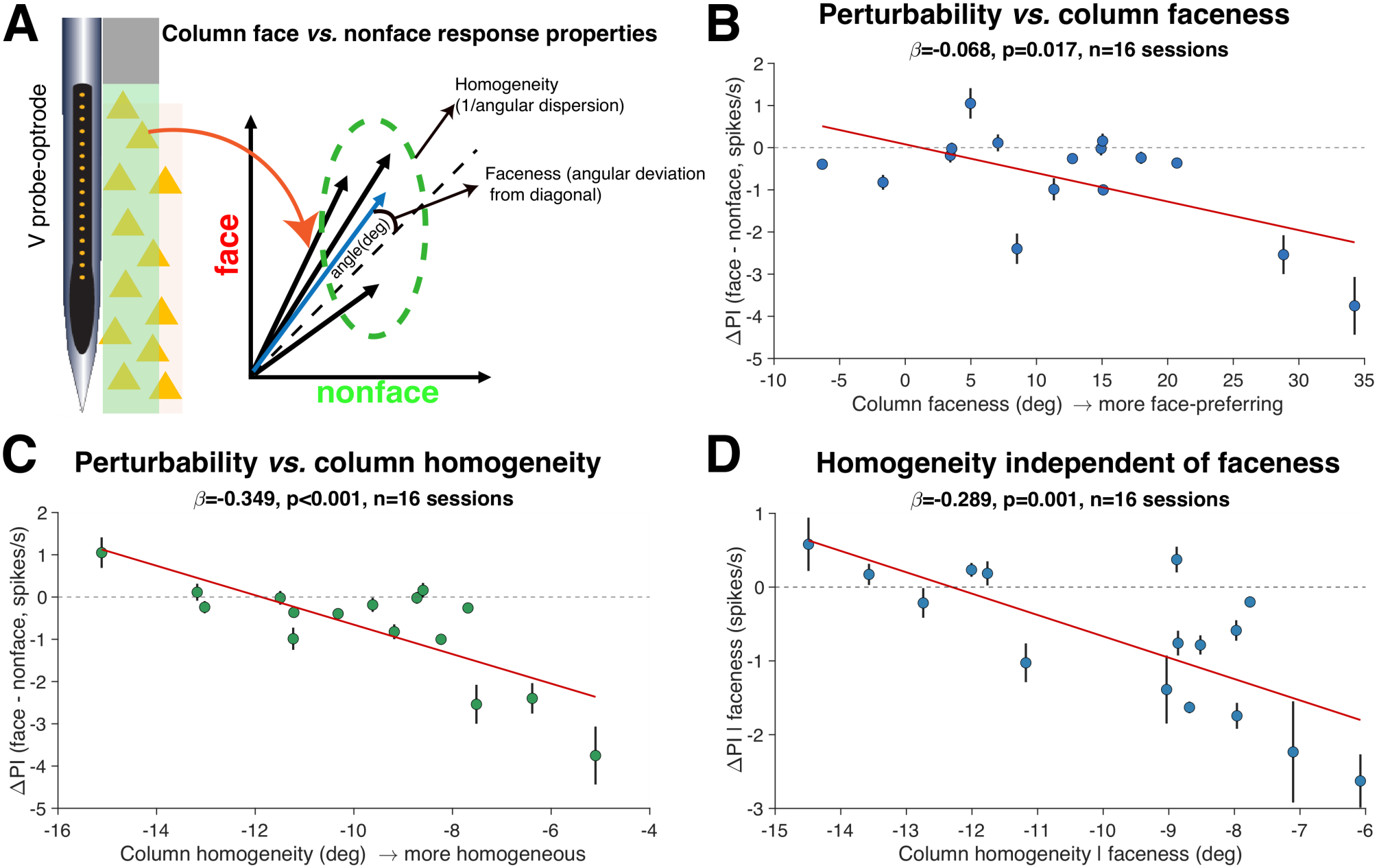
Column Faceness and Homogeneity Predict the Size of the Perturbability Difference. **(A)** Column face versus nonface response properties. Units recorded along the optrode are placed in the plane of their mean face and nonface responses, and each is summarized by the angle of its response vector relative to the diagonal. Faceness of a session is the angular deviation of the median unit from that diagonal toward face axis, so larger positive values mean a more face preferring column. Homogeneity is the inverse of the angular dispersion across units, estimated with the Qn scale estimator, so larger values mean a column whose units are more alike. **(B)** Session ΔPI against column faceness. Each point is one session, with dPI averaged across neurons and stimulation powers; error bars, s.e.m. across neurons and powers; red line, least squares fit. Panel titles give the slope in spikes per second per degree and its permutation p value. More face preferring columns show a more negative ΔPI. **(C)** Session ΔPI against column homogeneity. More homogeneous columns show a more negative ΔPI. **(D)** The same relation after regressing faceness out of both variables. Homogeneity predicts ΔPI beyond what faceness accounts for.

We then measured the relationship between the average difference in perturbability (ΔPI) of each session, averaged across neurons and stimulation powers, and either faceness or homogeneity. Both properties showed a significant negative relationship with ΔPI (faceness: β = −0.07 sp/s per degree, 95% bootstrap CI [−0.118, +0.008], R² = 0.35, permutation test, p = 0.017; homogeneity: β = −0.35 sp/s per degree, 95% bootstrap CI [−0.50, −0.13], R² = 0.59, p = 4.0 × 10⁻⁴; n = 16 sessions; Fig. 5B,C). That is, the higher the faceness or homogeneity of the recorded population, the lower its perturbability for faces relative to nonfaces. However, these two properties are not independent from one another. Neurons in face selective regions are alike in their responsiveness to faces, as the majority of them respond more strongly to faces than to nonfaces. Therefore, we performed an additional analysis in which we controlled for faceness when relating homogeneity to ΔPI (homogeneity | faceness). This analysis revealed a significant effect of homogeneity independent of the faceness of the recorded population (β = −0.29 sp/s per degree, 95% bootstrap CI [−0.40, −0.15], R² = 0.54, p = 0.0011, n = 16 sessions; Fig. 5D).

Taken together, these results show that the suppression the local network exerts on its perturbation while representing faces depends on the overall face preference of that network, as well as on the functional similarity of its neurons in representing faces.

### The network attenuates face perturbation along the visual manifold and partly deflects it away from it

Up to this point, perturbability has been characterized at the level of single neurons. However, visual information in IT cortex is carried by the pattern of activity across the population ^2,26^. The same amount of modulation in single neurons can therefore have very different consequences for the visual representation, depending on how it is distributed across the population. A perturbation that changes activity along the directions that distinguish one image from another alters the representation, whereas a perturbation of similar size along other directions leaves it largely intact. Because perturbability depends on the properties of the stimulated population, the network response to perturbation is best examined at this level. We therefore asked whether the lower perturbability for faces reflects an overall reduction of the perturbation, or a reduction specifically along the dimensions that carry the visual representation, as would be expected if the local network maintains its current representation. To address this question, we turned to state space analysis ^27–29^.

In this framework, each neuron is a dimension of the neural space, and the population activity for each image at each time point is a point in this space. The states visited across images and time typically reside in a low dimensional subspace of the neural space, referred to as the neural manifold ^30,31^. Here, we refer to the subspace spanned by the responses to our image set as the visual manifold, and to the dimensions orthogonal to it as the null space, since by construction activity changes along these dimensions do not alter the representation within the visual manifold ^32^. We then asked how the optogenetic displacement for faces differs from that for nonfaces relative to the visual manifold. Is the suppression exerted by the local network simply a net cancellation of part of the perturbation, irrespective of its direction relative to the visual manifold? Or is the perturbation deflected away from the visual manifold toward the null space, leaving the face representation relatively unaffected? (See Fig. 6A for the schematic of the framework)

**Figure 6.**
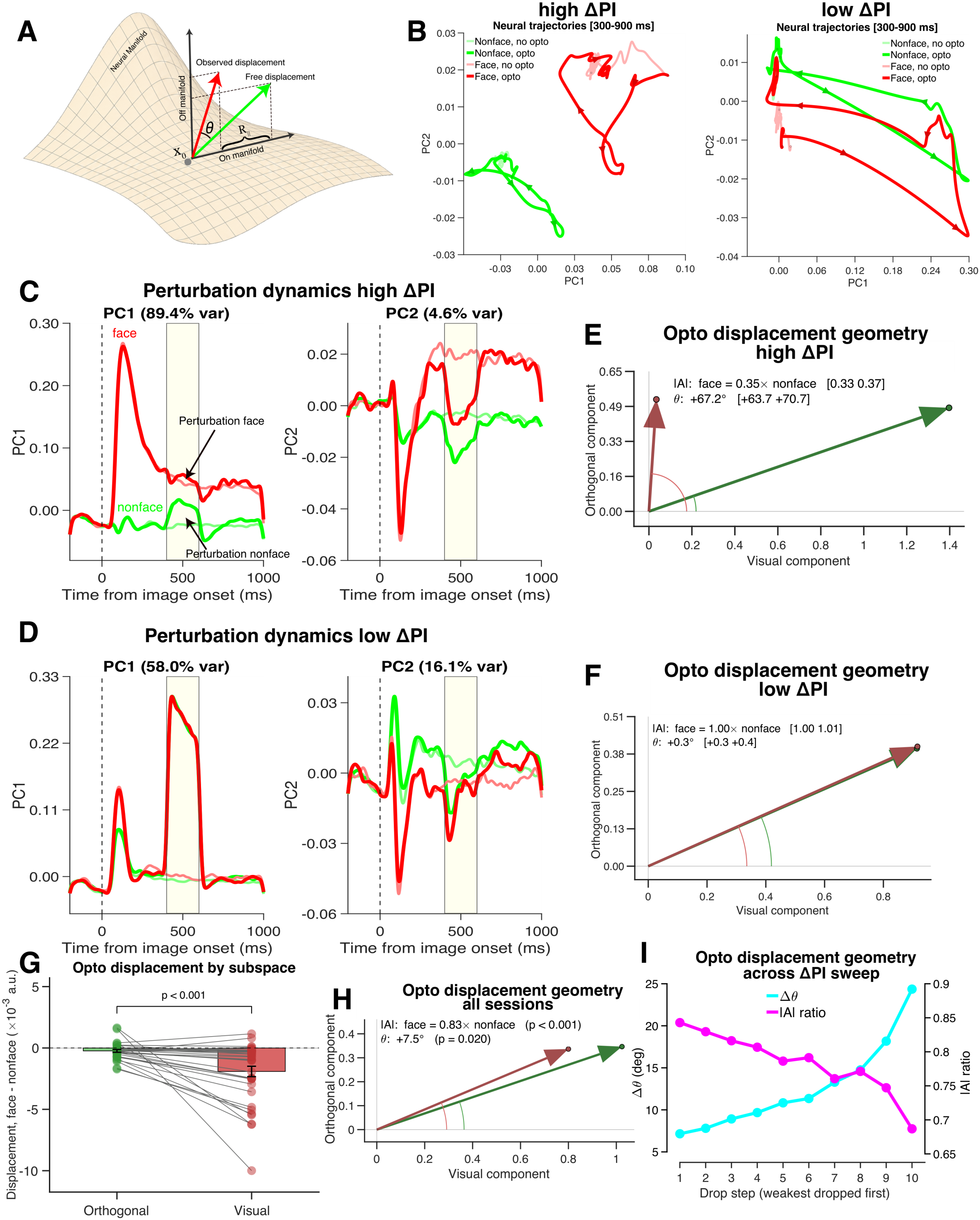
Optogenetic Displacement of Face Representations Is Attenuated along the Visual Manifold. **(A)** Geometry of the measure. From the population state at the moment of stimulation (x_n), a perturbation the network does not resist produces the free displacement (green). The observed displacement (red) can differ from it in two ways: it can be shorter, an attenuation of the perturbation, and it can be rotated by an angle θ off the manifold, a deflection into dimensions that do not carry the visual representation. R, the resistance, is the amount by which the observed displacement departs from its predicted on manifold projection. **(B)** Population trajectories from 300 to 900 ms after image onset, projected onto the first two principal components, for the session with the highest ΔPI (left) and the session with the ΔPI closest to zero (right), the latter recorded outside face selective regions. Face (red) and nonface (green), on trials with stimulation (saturated) and without (pale). **(C)** Perturbation dynamics in the high ΔPI session. Projections onto PC1 and PC2 across the trial, with the variance each component explains given above. Yellow shading marks the stimulation window, and arrows mark the perturbation of each category, the separation between trials with and without stimulation. **(D)** The same for the low ΔPI session. **(E)** Displacement geometry for the high ΔPI session. Mean displacement during the stimulation window for face (red) and nonface (green), in the plane of the visual and orthogonal components. The face to nonface ratio of |A| and the difference in θ are given with their bootstrap confidence intervals. **(F)** The same for the low ΔPI session, where the two vectors nearly coincide. **(G)** Difference in displacement between face and nonface conditions in the orthogonal and visual subspaces. Each line is one session and power; bars, mean ± s.e.m. **(H)** Mean displacement vectors across all sessions and powers inside face selective regions. Each face and nonface pair was normalized by its own mean magnitude before averaging, which equalizes scale across sessions and leaves every angle unchanged. **(I)** Face to nonface ratio of |A| and difference in θ as sessions were ordered by dPI and dropped one at a time, starting from the weakest effect.

For each recording session, we constructed the state space from trials without optogenetic stimulation, using PCA on population responses across images and time during image presentation (see Methods). Before PCA, we removed the time course shared across conditions, such that the principal components (PCs) captured differences between image representations. We defined the visual manifold as the first PCs explaining 85% of the variance, and the orthogonal subspace as the next PCs of the same number, serving as our estimate of the null space. We then computed the optogenetic displacement as the difference in population activity between trials with and without stimulation during the optogenetic window (400 to 600 ms), and measured its magnitude within the visual and orthogonal subspaces, separately for face and nonface conditions. The manifold and the displacement were estimated from independent halves of the data and corrected for noise (see Methods).

We first illustrate the effect in the two example sessions with the smallest and the largest perturbability effect (ΔPI = 0.16 and −3.98 sp/s; n = 55 and 29 neurons, respectively), the former recorded outside face selective regions. For each session, we projected the population activity of face and nonface conditions, with and without optogenetic stimulation, onto the first two PCs over the course of image presentation. In the session with near zero ΔPI, i.e. face = nonface perturbability, optogenetic stimulation displaced the neural trajectories of face and nonface conditions similarly, most prominently along PC1 (Fig. 6B,D). In contrast, in the session with the largest ΔPI, i.e., the highest resistance against perturbation during face presentation, stimulation displaced the nonface trajectory along PC1, whereas the face trajectory was barely displaced along this dimension (Fig. 6B,C). In this session, PC1 alone captured most of the visual variance (89%) and thus constituted the visual manifold. Along PC2, which therefore belonged to the orthogonal subspace, the opposite pattern emerged: the face trajectory was displaced slightly more than the nonface trajectory (Fig. 6B,C). This suggests that, in addition to an overall suppression of the perturbation, the network may deflect the perturbation away from the visual manifold toward the null space.

To explicitly quantify this, we computed the average optogenetic displacement during the optogenetic window along the visual (x axis) and orthogonal (y axis) subspaces. In this plane, the displacement of each condition is a vector with two properties: its amplitude, |A|, i.e., the length of the vector, and its angle, θ, from the visual axis (Fig. 6E, F). A net absorption of the perturbation predicts a smaller |A| for faces than for nonfaces, whereas a deflection away from the visual manifold predicts a larger θ for faces. In the session with the small ΔPI, face and nonface vectors almost completely overlapped, with virtually no difference in |A| or θ (|A| face/nonface ratio = 1.00, 95% resampling interval [1.00, 1.01]; Δθ = 0.3°, [0.3, 0.4]; Fig. 6F). In contrast, in the session with the largest ΔPI, the face vector was 0.35 of the nonface vector in amplitude (95% resampling interval [0.33, 0.37]) and was tilted further away from the visual axis by 67.2° ([63.7, 70.7]; Fig. 6E).

We then examined whether these observations held across all sessions recorded inside face selective regions. Similar to our ΔPI metric, we first computed the difference in displacement between face and nonface conditions, separately in the visual and orthogonal subspaces. This difference was significantly more negative in the visual than in the orthogonal subspace (face minus nonface displacement: −0.0019 vs. −0.0002 a.u. in the visual and orthogonal subspaces, respectively, n = 35 session and power combinations, Wilcoxon signed rank test, p = 2.4 × 10⁻⁵; Fig. 6G). This indicates that the lower displacement for faces is concentrated along the visual manifold rather than distributed randomly across the neural space. Consistently, across sessions, the face vector was 0.83 of the nonface vector in amplitude (geometric mean, p = 7.8 × 10⁻⁶) and was tilted further away from the visual axis by 7.5° (p = 0.020; n = 35; Fig. 6H). Thus, the perturbation of face representations was mainly absorbed by the network and, to a lesser extent, deflected away from the visual manifold.

Since sessions inside face selective regions displayed a range of perturbability effects, we next asked how |A| and θ relate to the strength of this effect. We sorted sessions by their ΔPI and progressively excluded the sessions with the weakest effect. At each step, we recomputed the average face to nonface ratio of |A| and the face minus nonface difference in θ (Δθ) across the remaining sessions. As sessions with weaker effects were excluded, the |A| ratio decreased from 0.84 to 0.69 and Δθ increased from 7.2° to 24.4° (from all 12 sessions to the 3 with the strongest effect; Fig. 6I; see Methods). This indicates that the more resistant a population is to perturbation at the level of single neurons, the more strongly it attenuates the perturbation and the more it deflects it away from the visual manifold.

Finally, we checked whether our results were limited to a particular choice of dimensions or to a single monkey, and whether they were specific to sessions recorded inside face selective regions. For this, we pooled neurons across sessions into pseudo populations, separately for each monkey inside face selective regions, for both monkeys combined, and for the control region outside face selective regions (see Methods). We then performed a dimension sweep analysis. We started with the first two PCs as the visual manifold and the next two as the orthogonal subspace, and progressively included more dimensions in both, up to 24 PCs each. Inside face selective regions, face displacement was consistently lower than nonface displacement in the visual manifold relative to the orthogonal subspace, across all tested dimensions and in both monkeys (interaction below zero at every dimensionality, in 88 to 99% of resampling draws for both monkeys combined, 72 to 87% in monkey N and 86 to 95% in monkey G; Supplementary Fig. 3). Moreover, this effect was specific to face selective regions, as it largely disappeared outside them (interaction −0.0006 to −0.0014 a.u. outside, compared with −0.0041 to −0.0087 a.u. inside; 57 to 74% of draws below zero; Supplementary Fig. 3).

### Recurrent, but not feedforward, networks reproduce the effect

Our results point to the existence of a recurrent mechanism in IT cortex that stabilizes the representation within the relevant population of neurons. In a feedforward motif, however, the only mechanism that can keep the activity of a neuron in check is its activation function. This mechanism resembles the ceiling effect that we described and ruled out in our data. To quantitatively test these two mechanisms against the perturbability effect, we constructed a feedforward and a recurrent network model and subjected both to simulated optogenetic stimulation.

For the feedforward model, we simulated the final stage of a feedforward architecture, the layer corresponding to IT cortex (Fig. 7A). This includes topographic deep artificial neural networks (TDANNs), in which face selective units form spatial clusters resembling face patches ^33,34^. In these architectures units within a layer do not interact, so the earlier stages only set the visual response of each unit, and nothing in the architecture lets the state of one unit depend on the state of its neighbors. We could therefore supply these responses directly and simulate a population of units with graded face selectivity. From this population, we selected strongly face selective units to mimic a face selective region, and weakly selective units to mimic the region outside it (see Methods). Each unit integrated its visual input with a membrane time constant of 30 ms and passed the result through an output nonlinearity, without any interaction between units within a layer. Optogenetic stimulation was modeled as an additional input current delivered to the units during the optogenetic window (400 to 600 ms). The simulated responses were organized in the same trial structure as our recordings and analyzed with the same pipeline. We first used a rectified linear (ReLU) activation function, which does not saturate, consistent with the absence of a ceiling in our data. Under this regime, ΔPI was exactly zero in every unit (ΔPI = 0 sp/s in all 50 units; Fig. 7B). With a non-saturating activation function and no interactions within the layer, optogenetic input adds the same amount to a unit’s output whatever the visual drive, so face and nonface perturbability cannot differ. No statistical test applies. To give the feedforward model the best chance, we then replaced the activation function with a sigmoid whose parameters (ceiling, gain, midpoint and baseline) were drawn for each unit from fits to the input output relationship of our recorded neurons across stimulation powers. Similarly, faces were not less perturbable than nonfaces (ΔPI = +2.40 sp/s, 95% bootstrap CI [1.70, 3.21], p = 1.00; Fig. 7B), in contrast to the recorded ΔPI of −1.03 sp/s. Thus, the activation function of single units alone, even when constrained by our data, cannot account for the lower perturbability for faces.

**Figure 7.**
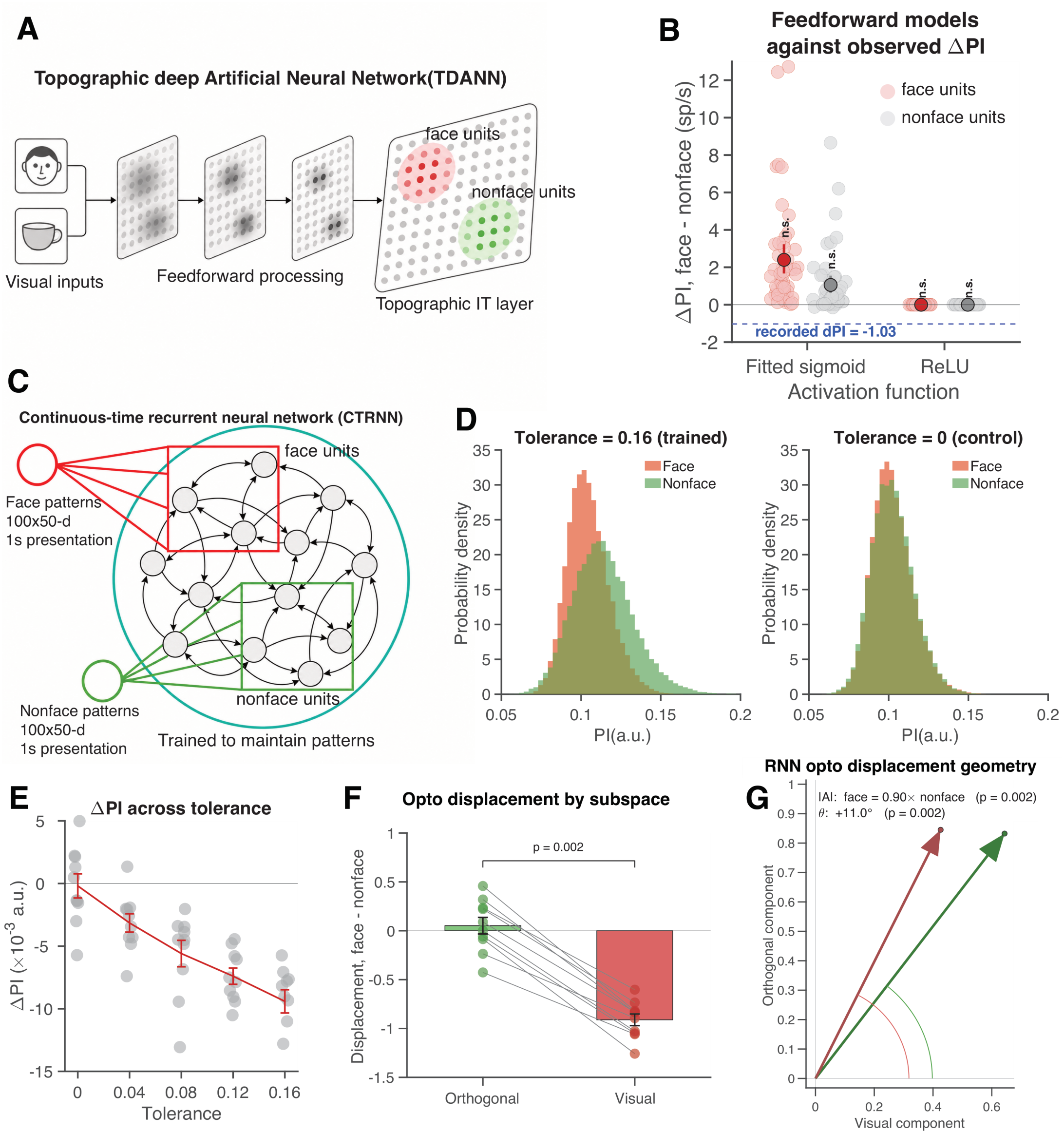
A Recurrent Network, but Not Feedforward Models, Reproduces the Lower Perturbability for Faces. **(A)** Feedforward model. Visual input passes through successive feedforward stages to an IT layer holding face units and nonface units, with no interaction between units within the layer. Each unit integrates its visual drive and passes it through a static activation function, and optogenetic stimulation is an additional current delivered during the stimulation window. **(B)** Feedforward models against the observed effect. ΔPI of each model unit under a sigmoid activation function whose parameters were fitted to the recorded neurons (left) and under a rectified linear function (right), shown separately for face units (red) and nonface units (gray). Points, individual units; filled markers with error bars, mean ± s.e.m. The dashed blue line marks the ΔPI measured in the recordings. Neither activation function reproduces the negative ΔPI observed in the recordings both falling far short of the recorded value. **(C)** Recurrent model. A continuous time recurrent network of 200 units, comprising 50 face selective, 50 nonface selective and 100 neutral units, connected through a trainable recurrent weight matrix. Face and nonface patterns, 100 of each and 50 dimensional, were delivered to the corresponding selective population for 1 s, and the network was trained to reach and hold the pattern while all other units stayed at baseline. **(D)** Distributions of perturbability for face (red) and nonface (green) stimuli, in networks trained with a tolerance of 0.16 for nonface representations (left) and in control networks in which both categories were held with zero tolerance (right). The two distributions separate only when the nonface representation is given the looser tolerance. **(E)** ΔPI of the recurrent networks as a function of the tolerance with which nonface representations were held. Gray points, individual networks, ten per level; red, mean ± s.e.m. with a linear fit. ΔPI becomes progressively more negative as the tolerance increases. **(F)** Difference in displacement between face and nonface conditions in the orthogonal and visual subspaces of the network activity. Each line is one network; bars, mean ± s.e.m. **(G)** Mean displacement vectors for face (red) and nonface (green) in the plane of the visual and orthogonal components. The face to nonface ratio of |A| and the difference in θ are given with their p values.

We then asked whether recurrent interactions could account for the effect. We constructed a continuous time recurrent neural network (CTRNN) of 200 units with softplus activation. It consisted of 50 face selective, 50 nonface selective and 100 neutral units, connected through a trainable recurrent weight matrix (Fig. 7C). The network received 100 face and 100 nonface stimuli, each defined as a 50 dimensional input pattern delivered to the corresponding selective units for 1 s. The network was trained to reach and hold a target activity pattern for each stimulus over the course of the trial: selective units held the input pattern, and all other units remained at baseline. Apart from unit biases, the recurrent weights were the only trained parameters, so any difference between face and nonface perturbability had to arise from recurrent interactions. To capture the specialization of face selective regions, we varied the tolerance with which the network had to hold each representation. The face representation was always held with zero tolerance, i.e., with high specificity. In contrast, the nonface representation was allowed to deviate from its target within a tolerance ranging from 0, a control condition in which faces and nonfaces were trained identically, to 0.16. For each tolerance level, we trained 10 networks with different random initializations (see Methods).

After training, we simulated optogenetic stimulation by adding an input current to a random subset of 10 units (20%) of the population selective to the presented stimulus during the optogenetic window (400 to 600 ms). This mirrored the stimulation of neurons in their preferred representational state. We quantified perturbability as the displacement that stimulation induced in the activity of the remaining, unstimulated units, and computed ΔPI as the difference between face and nonface perturbability. When faces and nonfaces were trained with equal tolerance, their perturbability did not differ (ΔPI = −0.0002 ± 0.0010 a.u., mean ± SEM, n = 10 networks, Wilcoxon signed rank test, p = 0.85; Fig. 7D right). However, when nonface representations were trained with a higher tolerance, faces became less perturbable than nonfaces (tolerance 0.16: ΔPI = −0.0094 ± 0.0009 a.u., n = 10 networks, p = 0.0020; Fig. 7D left), reproducing the effect observed in face selective regions.

To test whether this effect is systematically driven by the specificity with which representations are held, we varied the tolerance for nonface representations from 0 to 0.16, while keeping face representations at zero tolerance. At each tolerance level, we trained 10 networks with different random initializations. ΔPI became progressively more negative as the tolerance increased (from −0.0002 ± 0.0010 to −0.0094 ± 0.0009 a.u.; Spearman ρ = −0.81, n = 50 networks, p = 1.9 × 10⁻¹²; Fig. 7E). Thus, the more strictly a representation is held relative to another, the less perturbable it is. This indicates that perturbability in the network is determined by the specificity of the representation rather than by the stimulation itself.

Finally, we applied a similar state space analysis to the network activity. As in the neural data, the difference between face and nonface displacement was more negative along the visual manifold than along the orthogonal subspace (face minus nonface displacement: −0.91 vs. +0.05 a.u. in the visual and orthogonal subspaces, respectively, n = 10 networks, Wilcoxon signed rank test, p = 0.0020; Fig. 7F). Moreover, the face displacement vector was smaller in amplitude and tilted further away from the visual axis than the nonface vector (|A| face/nonface ratio = 0.90, geometric mean, p = 0.0020; Δθ = +11.0°, p = 0.0020; n = 10 networks; Fig. 7G). The network thus reproduced both the attenuation and the deflection of the perturbation observed in IT cortex.

Together, these results show that the lower perturbability for faces cannot be explained by the activation function of single neurons in a feedforward architecture. Instead, it emerges in a recurrent network trained to hold face representations with high specificity.

## Discussion

Here we report a striking phenomenon in macaque IT cortex, using optogenetic techniques that allow to directly and simultaneously perturb and record the activity of individual neurons. We show that optogenetically induced modulation of neural activity, or perturbability as we refer to it, depends on the state of the local network. This state itself is set by the visual stimulus. While face stimuli were presented to the animal, neurons in face selective regions became less perturbable. We further characterized this phenomenon and showed that (1) it emerges within a few milliseconds of stimulation onset, pointing to a local origin within IT cortex; (2) it depends on the representational properties of the stimulated population, such that the more face selective and homogeneous the population, the stronger the network resists perturbation; and (3) the network responds to perturbation in a structured rather than random manner. It mainly dampens the perturbation along the visual manifold while representing faces, and to a lesser extent deflects it toward dimensions orthogonal to the visual manifold. Finally, these effects were reproduced by a recurrent network trained to hold face representations with high specificity, but not by feedforward models, even when their activation functions were informed by our data.

Our core finding, that perturbability at the neural level depends on the visual stimulus, parallels a recent curious observation at the behavioral level: detectability of optogenetic stimulation in IT cortex depends on the choice of images that are viewed at the time of stimulation ^35,36^. This behavioral finding suggests an interaction between stimulus selectivity and perturbability, but does not establish it. Our results offer a candidate neural basis for this observation and make a specific experimental prediction: stimulation of a face selective region should be harder to detect while the monkey views faces. This prediction can be tested directly by combining the perturbation detection task with targeted stimulation of face selective regions.

### A local origin of the perturbability effect

The network response to perturbation emerged almost immediately, within a few milliseconds of stimulation onset. This timing is too short for a feedback signal to travel to downstream areas and back, and points to an origin within local IT circuits rather than long range feedback from other brain areas ^20,21^. Several local mechanisms could, in principle, produce such a fast and state dependent response. One is divisive normalization, in which the response of each neuron is scaled by the pooled activity of its neighbors ^18,37^. Notably, optogenetic stimulation in macaque early visual cortex has been shown to engage normalization, such that its effect depends on the concurrent visual drive ^38^. Another is the recruitment of local inhibition by the stimulated excitatory neurons, as in a strongly coupled, inhibition stabilized network, where stimulating a subset of excitatory neurons can suppress other neurons in the network ^39,40^. The suppression we observed in some neurons when stimulation was delivered during face presentation is reminiscent of such dynamics. Our data do not distinguish between these implementations. However, they share a key property with our observations: the response to perturbation is shaped by interactions among neighboring neurons that depend on the ongoing state of the network. Mechanisms acting within single neurons, such as adaptation following the stronger transient response to faces, could also reduce excitability. However, such mechanisms are less likely to explain why perturbability depended on the homogeneity of the stimulated population independent of its face preference, or why the perturbation was attenuated along specific dimensions of the population activity. In this sense, our results provide evidence for fast, local, state dependent recurrent interactions in IT cortex, regardless of their specific implementation.

### Feedforward and recurrent motifs of visual processing

The perturbability effect we report here can be interpreted in the context of the network architecture underlying visual processing. A long standing question is how neurons are connected together to form a network that supports visual perception. A growing number of computational models have been proposed for this function ^41–43^, and most follow one of the two following architectural motifs.

In the first architectural motif, neurons are arranged serially, forming layers of processing stages. Each unit in a given stage receives a weighted sum of inputs from the previous stage, passes it through its activation function, and sends the output to the next stage. This motif, exemplified by state of the art deep neural networks (DNNs), has garnered substantial support. It has been successful in explaining the activity of individual neurons ^44^ and neural populations ^45,46^, as well as performance across a battery of visual tasks^47^. Despite this success, how this motif is implemented in the brain remains unclear. It also largely relies on error backpropagation for learning, which is difficult to reconcile with the physical constraints of biological networks ^48,49^.

In the second architectural motif, neurons are connected to each other within a single layer, and interact in time. There is an ongoing push and pull among neurons until their collective activity settles into a stable state, which can be regarded as the representation of the stimulus by the population. In this view, rather than evolving serially through layers of interconnected neurons, information emerges as the network state evolves in time until it reaches a stable state. This dynamics is largely determined by the weights with which neurons are connected to each other. This motif, exemplified by Hopfield and related attractor networks ^50^, has been less frequently used to explain visual phenomena. However, it holds the advantage that it can be trained through Hebbian, pseudoinverse, or other biologically plausible learning rules ^51,52^.

These motifs form extreme ends of a spectrum and the structure of the brain stands in between. The reason for separating them here is to ease the discussion by balancing them against each other as separate components of the computational architecture of the visual system. That said, our findings are more compatible with the second motif. In a feedforward network, the only mechanism within a unit that can keep its activity in check is its activation function. Under a saturating activation function, a unit operating at a higher activity level, as face selective neurons do when responding to faces, has less headroom before reaching its ceiling. We ruled out this possibility through a series of independent analyses. Consistently, a purely feedforward model failed to reproduce the perturbability effect, both with a ReLU activation function and with a sigmoid activation function constrained by our data. In contrast, a recurrent network reproduced the effect, as well as its geometry on the neural manifold, when trained to hold face representations with higher specificity than nonface representations, as would be expected of a face selective region. Importantly, this asymmetry did not produce any difference in perturbability in the feedforward model, and the recurrent network showed no difference when faces and nonfaces were trained identically. This indicates that it is the combination of recurrent interactions and a precisely held representation, rather than either alone, that gives rise to the effect. We note that our recurrent model was trained with gradient descent for convenience. Its purpose was to test whether recurrent interactions can give rise to the perturbability effect, not to model how these interactions are learned. Similarly, our model shows that such a network is sufficient to reproduce our observations, not that IT cortex acquires its representations in this way. Future studies should train such networks with biologically plausible learning rules and test whether they reproduce both IT like visual representations and the perturbability effect we observed.

### Local interactions rather than downstream readout

The local origin of the perturbability effect may also reveal something about how processing is organized across brain areas. A common assumption in systems neuroscience is that processing is modular. A complex function is broken down into smaller processes, each assigned to a specific brain area, and these modules work together to perform the function as a whole. Under this assumption, a downstream module receives the output of an upstream module, processes it, and may send feedback to it. An artificial perturbation of IT activity would then be read out by downstream areas, such as the frontal cortex ^53,54^, which could respond by sending feedback to IT. We did not find evidence for such a delayed response within our stimulation window. Instead, the network response was already present within a few milliseconds and was determined by the local state of IT. Given that stimulation of IT cortex has perceptual consequences ^13,35^, this raises an intriguing possibility. The local interactions that shape the state of IT, rather than a downstream readout alone, may play a central role in producing perception. Building on this, we hypothesize that perception is a product of neural interactions reaching a stable state within IT cortex, more so than a product of reading out the representations that IT produces. Our data do not rule out contributions of feedback at later times or a role for downstream readout in behavior. This hypothesis can be tested by relating the stability of IT states to perceptual reports on a trial by trial basis.

### Implications for neural control

Our findings also bear directly on the overarching goal of causal vision studies: generating desired neural activity patterns artificially, as needed for visual prostheses. They show that the effect of stimulation is not determined by the stimulation alone, but also by the state of the network at the time of stimulation. A network engaged in its preferred representation dampens the perturbation and partly redirects it away from the dimensions that carry visual information. Stimulation protocols that ignore the ongoing state of the network may therefore be least effective exactly where they are most needed. Conversely, protocols that take the network state into account, for example by timing or shaping the stimulation relative to the ongoing representation, may steer activity toward a desired state more effectively.

### Limitations

Our experiment was constrained by several factors. First, we used custom designed Vprobe optrodes to deliver light and record across a cortical column. The sampling of the neural population was therefore biased toward depth rather than the cortical surface, which might have biased our measurement of the population response to perturbation. Notably, if the perturbation engages a network response, its effects are expected to spread beyond the stimulated column as the perturbation ripples across the IT network. Our local measurement therefore likely underestimates the network response, and it is all the more notable that we detected it at the very site of stimulation. Simultaneous perturbation and recording across a larger extent of IT cortex is limited by the current state of optogenetic recording arrays, and we encourage future efforts to address this shortcoming.

Second, we measured perturbability while the monkeys were passively viewing images, not engaged in a visual task. We therefore cannot answer whether task engagement affects perturbability. IT representations are not dramatically affected by visual discrimination tasks compared to passive viewing ^55,56^. However, detecting direct cortical perturbation requires learning, albeit over a few sessions ^35,36^, suggesting that a different mechanism is at work. It is thus conceivable that local IT interactions are readjusted through learning to detect cortical perturbation. Perturbability, as a network response to perturbation, may then be altered in a perturbation detection task, a prediction to be tested in future experiments.

Third, our opsin was expressed in excitatory neurons, so the perturbation we applied was specific to this cell population. The contribution of inhibitory neurons to the network response therefore remains to be determined.

Finally, the visual manifold was estimated from a limited set of images, and a richer image set would provide a more complete characterization of the dimensions that carry visual information.

In conclusion, this study provides evidence for fast, local, state dependent recurrent interactions in IT cortex, more compatible with a recurrent, attractor-like network motif, or “recurrent engine” as we name it, than with a purely feedforward one. However, we do not aim to dismiss the feedforward motif, which has already been highly successful in explaining a great deal of neural and perceptual phenomenology ^44–46^. In fact, a complete account might require a combination of the two motifs, with feedforward processing setting the initial state of the network and recurrent interactions shaping and holding it over time. Future experiments should aim to reveal how such a combined solution is implemented in neural circuits. A desired network should be biologically plausible in its structure and learning rule, while respecting brain anatomy and the phenomenology reported so far.

## Author contributions

B.K., R.A., and A.A. conceived the study. B.K., A.X.D., and R.A. conducted the experiments and collected the data. B.K. performed all analyses and wrote the first draft of the manuscript. C.M.S. contributed to the interpretation of the results and critically reviewed and revised the manuscript. All authors reviewed and approved the final manuscript.

## Data availability

The data underlying the figures will be deposited in a public repository and made available upon publication of the peer-reviewed article.

## Code availability

The code used to generate the figures will be deposited in a public repository and made available upon publication of the peer-reviewed article.

## Acknowledgments

We are especially grateful to Carlos Mejias-Aponte, for his generous support and help in designing the optrode. We thank Leor Katz for insightful technical and scientific discussions and Bruno Averbeck for his guidance on the manifold analysis.

We also thank the NIMH Section on Instrumentation for its critical support, especially Katherine Cameron, Cammille Rood, and Dave Ide for their help in designing and 3D printing the chambers, and Microdrive platforms. Anatomical MRI scans were acquired at the Neurophysiology Imaging Facility Core (NIMH, NINDS, NEI).

B.K. is supported through the NIH Graduate Partnerships Program (GPP).

The contributions of the NIH authors are considered Works of the United States Government. The findings and conclusions presented in this paper are those of the authors and do not necessarily reflect the views of the NIH or the U.S. Department of Health and Human Services.

## Materials and Methods

### Animals

Two adult rhesus macaques (Macaca mulatta) took part in this study, monkey N (male, 11 years, 11.5 kg) and monkey G (female, 7 years, 6 kg), with ages and weights given at the start of recording. Each animal was implanted with a head post and a recording chamber. All procedures complied with the NIH Guide for the Care and Use of Laboratory Animals and were approved by the Animal Care and Use Committee of the National Institute of Mental Health (protocol LN-28).

### Surgical procedures and viral injections

#### Chamber implantation

Each animal was implanted with a circular PEEK recording chamber (15 mm in diameter, Crist Instrument, now Mountainside Innovations), tilted by 12 degrees to improve angular access to IT cortex. The chamber was positioned to cover posterior and central IT as far as possible. All recordings and injections were made through this chamber.

#### Injection targeting

We targeted the injections at the approximate location of the face patches in the lower bank of the superior temporal sulcus (STS), using anatomical landmarks that predict face patch locations. ^16^. Following a previously describe procedure, ^57^ we localized the grid on a high resolution T1 weighted MRI with the chamber filled with Gd-DTPA, and selected the grid hole and depth for each target. The grids were designed in house and printed by the NIMH machine shop, with holes sized for 21 gauge tubing. In monkey N, we targeted the middle face patches of the left hemisphere with the injection centered at 24 mm lateral and 9 mm anterior (stereotaxic coordinates relative to ear bar zero). Similarly, in monkey G, we targeted the middle face patches of the right hemisphere at 21 mm lateral and 5 mm anterior. In monkey N, we also injected a site outside the face patches at 18 mm lateral and 6 mm anterior, to serve as a control region. In later recordings, light evoked responses showed that viral expression extended approximately 1 to 2 mm around each injection site mainly posterior and medial to it in monkey N, both inside and outside the face patch, and anterior and lateral to it in monkey G. The face selectivity of the recorded neurons confirmed that the stimulated and recorded sites fell inside or outside the face patches as intended. ^11,12,58^ Because we did not localize the patches with fMRI, the assignment to ML and MF is putative, and we refer to the recorded sites as face selective regions throughout.

#### Viral construct

We injected rAAV5-CaMKIIa-C1V1(E122T/E162T)-TS-EYFP (UNC Vector Core; lot AV4816C; 8 × 10¹² vg/mL, in PBS with 350 mM NaCl and 5% D-sorbitol), following previous studies of the perceptual consequences of optogenetic stimulation in IT cortex.^35,59^ Under the CaMKIIa promoter, this construct is expressed mainly in excitatory pyramidal neurons.^60^ C1V1 is a light gated, nonselective cation channel that is most sensitive to green light.^61^ Its opening depolarizes the transduced neurons.

#### Injection procedure

At each cortical injection site, we injected a total of 50 µL of virus across five depths. Using MRI, we first defined a target point at two thirds of the cortical thickness, measured from the pial surface. We then injected 10 µL at each of five depths, starting 2 mm below the target, ending 2 mm above the target. At each depth, the viral solution was infused at 0.5 µL/min for 20 min, followed by a 10-min waiting period, to allow the virus to diffuse into the tissue, before withdrawing the canula to the next depth. Injections were performed using a 30-gauge stainless steel cannula connected to a 50 µL gastight syringe (1700 series, Hamilton), driven by a syringe pump (Pump 11 Elite, Harvard Apparatus). The cannula was advanced through the grid with a microdrive mounted on a tower (NAN Instruments).

To assess targeting accuracy, we added manganese (Mn²⁺) to the virus as an MRI contrast agent. Immediately after the injections, we acquired an MRI, in which the Mn²⁺ signal marked the injection sites.^62,63^ After the injections, we waited six weeks for the virus to express.^10,35^ During this period, the monkeys continued training on the fixation task.

### Optrodes and light delivery

We built custom optrodes by attaching an optical fiber to a linear multielectrode array. For recording, we used a 24 channel V-Probe (Plexon, PLX-VP-24-15SE(50)-(210-120)-(640-20)-300-(1)CON/32m-V-PEDOT). Its 15 µm diameter, PEDOT coated contacts are spaced 50 µm apart, spanning 1.15 mm. The shaft is 210 µm in diameter, and the deepest contact sits 300 µm from the tip. For light delivery, we used a multimode fiber patch cord (Doric Lenses, MFP_200/230/900-0.48_3m_FC-FC; 200 µm core, 0.48 NA).

We tapered the fiber end with a vertical puller (PE-2, Narishige). We first heated the fiber at heater level 5.5 to melt its coating, and then at heater level 5 with magnet level 0.5 to pull a taper. Under a microscope, we cut the upper section of the taper flat with a diamond knife, which left a flat tip free of coating that emitted light along the length of the probe.

The fiber was aligned with the probe shaft, with its tip 400 µm above the most superficial contact. In this position, the light illuminated the column of tissue around the recording contacts, so we could record directly from the stimulated neurons. The fiber itself stayed out of the recorded tissue, which minimized damage while still delivering enough light across the column. The fiber was glued to the probe with Loctite 495. Both were held together by polyimide tubing (MicroLumen; 470 µm inner diameter) that ended approximately 3 mm above the fiber tip.

To protect the optrode during insertion, we housed it in a 23 gauge stainless steel tube (Vita Needle) that served as a sleeve and carried the optrode through the guide tube. This substantially increased the durability and reliability of the optrodes and the yield of the experiments.

Light was generated by a 532 nm laser coupled to a 100 µm fiber (CivilLaser, LSR532NL-FC-200; maximum output 195 mW). Its output power was set by an analog command voltage delivered from an analog output controlled by MonkeyLogic. The laser fiber was connected to a multimode fiber optic switch (Luminos Photonics, CO12; 105/125 µm step index fiber, 0.22 NA, FC/PC connectors, index matched), and the switch output to the optrode fiber. In stimulation trials, the laser was turned on at the selected power from 100 to 700 ms after trial onset. A digital output of the Ripple system then opened the switch at 400 ms and closed it at 600 ms. Gating the light with the switch, rather than with the laser itself, produced square pulses with precise timing. Light power at the tip of the optrode fiber was measured for each command voltage with an integrating sphere power sensor (Thorlabs, S140C). Tip power rose from approximately 4 mW at 2 V to 30 mW at 3 V and 50 mW at 4 V, which was the range used in the experiments.

### Neural recording

Recordings were made through a guide tube made from 21XX gauge stainless steel tubing (Vita Needle), cut and beveled by hand. The guide tube, with the stylet of a 23 gauge spinal needle (BD, 23 G × 3.5 in) inside it, penetrated the dura. The stylet was then removed, and the optrode, inside its sleeve, was loaded into the guide tube. The optrode was lowered with a microdrive mounted on a tower (NAN Instruments). Once spiking activity appeared on any channel, we advanced it slowly, at 1 to 3 µm/s, until neural activity was observed across all channels. We then waited 10 min for the recording to stabilize before starting the experiments. Because the visual selectivity and optoneurometric experiments came first, the main experiment typically started more than 20 min after the optrode was positioned.

Neural signals were recorded with a Grapevine system (Ripple Neuro) at 30 kHz. In the visual selectivity and optoneurometric experiments, spikes were detected online from the spike band signal (250 Hz high pass) by automatic thresholding in Trellis (Ripple Neuro), with the threshold set at −4.5 times a running noise estimate based on the median absolute deviation. The multiunit activity of each channel was analyzed. In the main experiment, spikes were sorted offline with a semiautomatic procedure.^64^ After automatic clustering, we inspected the waveforms and interspike interval distribution of each cluster, compared clusters across neighboring channels, and merged clusters with matching properties.

We recorded 17 sessions: 6 inside the face patch and 5 outside it in monkey N, and 6 inside the face patch in monkey G. Recordings were made through grid holes around the region of strongest expression, centered approximately at 22 mm lateral and 7 mm anterior inside the face patch in monkey N, 21 mm lateral and 6 mm anterior in monkey G, and 18 mm lateral and 5 mm anterior outside the face patch in monkey N.

### Apparatus

Experiments were conducted in a dark room using NIMH MonkeyLogic ^65^ (version 2.2.47) in MATLAB (R2023b, MathWorks). Monkeys were head fixed and positioned 57 to 59 cm from a 32 inch, 1920 × 1080 pixel, 120 Hz LCD monitor (Display++, Cambridge Research Systems). Because the viewing distance varied slightly across sessions, eye position was calibrated at the start of every session. Eye position was tracked monocularly with corneal reflection and pupil tracking (EyeLink 1000 Plus, SR Research) at 1000 Hz.

### Visual stimuli

The main experiment used 10 grayscale images: three faces (two macaque faces, one with a neutral and one with an open mouth expression, and one human face) and seven nonface objects (a macaque body, a house, a planet, a snake, scissors, a maple leaf and a half apple). The visual selectivity experiment used 110 grayscale images: 32 faces (macaque and human faces varying in view and expression) and 78 nonface images of various categories, including animate and inanimate, natural and manmade objects.

### Experimental sessions

Each recording session consisted of three experiments, run in the following order.

#### Visual selectivity experiment

We first ran a rapid serial visual presentation experiment to confirm that the recorded sites were visually responsive and to measure their face selectivity. Each image was shown for 200 ms, followed by a 200 ms blank interval, and was repeated 4 to 7 times. Immediately after this experiment, we inspected the peristimulus time histogram (PSTH) of each channel across all images. A channel was considered visually responsive if its firing rate 50 to 250 ms after image onset differed significantly from the −150 to 50 ms baseline (paired t test, p < 0.001), confirmed by visual inspection of the PSTH. We continued the session only if more than half of the channels were visually responsive.

#### Optoneurometric experiment

Next, we ran an optoneurometric experiment to choose the light powers for the main experiment. Monkeys fixated a central point on a gray screen with no image, in trials that matched the timing of the main experiment (1 s trials with a 200 ms intertrial interval). In each trial, a square light pulse was delivered 400 to 600 ms after trial onset, at one of 7 to 10 command voltages linearly spaced from 2 to 4 V (approximately 15 to 100 mW at the laser output).

For each channel, we computed the firing rate during the light pulse (400 to 600 ms) at each power. We also computed the firing rate 50 to 250 ms after trial onset, before the pulse, to serve as the no light baseline (power 0). We plotted this response against light power and, for visualization, fitted a Weibull function to each curve. Light evoked responses typically stayed near baseline at low powers and then rose roughly linearly, resembling a softplus function. We chose as the low power the value that increased firing by approximately 20% over baseline. We then set the medium and high powers by adding steps of 0.1 to 0.2 V (approximately 5 to 10 mW), depending on the overall light sensitivity of the session.

Channels differed in their sensitivity to light, depending on their distance from the fiber tip and on local viral expression. The aim was therefore not to calibrate each channel precisely, but to choose powers that drove the recorded population across a range of its dynamic range.

#### Main experiment

Monkeys performed a passive fixation task. A central fixation point (red, 0.2 dva) was shown on a gray background (RGB 127, 127, 127), and monkeys had to keep their gaze within 2 dva of it. Monkeys acquired fixation by holding it for 500 ms, after which trials were presented continuously as long as fixation was maintained. In each trial, an image (5 dva) or no image was presented for 1000 ms, superimposed on the fixation point, and was followed by a 200 ms intertrial interval. In the no image condition, only the gray background and fixation point were shown.

Each block contained 52 conditions: 13 visual conditions (the 10 images and three repetitions of the no image condition), each crossed with four light conditions (no light, or one of the three powers chosen in the optoneurometric experiment). Light was therefore delivered in 75% of trials, and the no image condition made up approximately 23% of trials. We repeated the no image condition more often to make its estimate more reliable, because it serves as the reference for the perturbability index (PI, the optogenetic modulation for an image minus the optogenetic modulation for no image).

Conditions were presented in pseudorandom order within each block. If the monkey broke fixation, the trial was aborted and its condition was moved to the end of the block. A block ended only when every condition had been completed. Monkeys received a drop of juice every 2 to 3 s of continued fixation. We continued as long as the monkey was motivated to work, which resulted in 50 to 100 repetitions of each condition per session.

### Spike data preparation

Broadband signals were recorded at 30 kHz from the 24 contacts of the optrode (Ripple Grapevine). Offline, the selected channels were referenced to their common median, bandpass filtered between 300 and 3000 Hz (third order Butterworth) and processed in 10 s chunks with a streaming filter so that no edge artifact was introduced at chunk boundaries. For each channel, the noise level was estimated from the first 30 s of the recording as σ = median(|x|)/0.6745, and spikes were detected as negative crossings of a threshold set at −4.5σ, with a refractory period of 0.8 ms. For every detected spike we extracted a waveform spanning 0.5 ms before to 1.5 ms after threshold crossing (61 samples) and realigned it to its trough within a window of ±0.4 ms.

Waveforms from each channel were then sorted with an automatic algorithm based on adaptive spike detection and a mixture of skew t distributions.^64^ Clusters were labelled as isolated single units, as multiunit activity, or as noise, and noise clusters were discarded. Spike times of the surviving clusters were aligned to image onset and binned at 1 ms from −199 to 1000 ms, and each trial was tagged with its image identity and light power from the digital event codes of the recording system.

### Unit inclusion

Sorting output was curated by hand for every session. For each cluster we inspected the mean waveform, the interspike interval distribution, the stability of firing across the session, and the peristimulus time histograms for the visual and optogenetic conditions. Clusters on the same channel whose waveforms and spike level properties matched closely were merged, and the same waveform appearing on two or three neighbouring contacts was treated as one unit and merged across channels. Where waveform and spike level properties were inconclusive, we compared the peristimulus time histograms of the candidate clusters: closely matching histograms were taken as additional evidence for a single neuron, and clearly different ones as evidence for separate neurons. Isolated single units and merged multiunits were saved separately.

A unit entered the analyses only if it was both visually and optogenetically responsive. Visual responsiveness was tested by comparing the firing rate 50 to 250 ms after image onset with the rate in the −150 to 50 ms baseline, across all image trials (Wilcoxon signed rank test, p < 0.01); because light was delivered only after 400 ms, trials with and without light both contributed. Optogenetic responsiveness was tested after removing the visual condition from each trial’s firing rate 400 to 600 ms after image onset, by subtracting the mean rate of all trials sharing that image. Residual rates at each light power were compared with those of trials without light (Wilcoxon rank sum test, p < 0.05), and a unit was included if at least one power reached significance. Only the powers that passed entered subsequent analyses for that unit, and every mean required at least three trials. Units suppressed by light were retained, and where an analysis depended on the direction of modulation (the input output slope of the ceiling controls), modulation was expressed in each unit’s own direction.

### Population raster

To summarize the effect of light across the recorded population, we computed the peristimulus time histogram of every visually responsive unit, inside and outside the face patch, across all trials with light, pooling images and the three powers, in 5 ms bins from −150 to 1000 ms. Each histogram was z scored against the unit’s baseline (−150 to 50 ms), using the mean baseline rate of the same trials and the standard deviation of baseline rates across all trials, with a floor of 1 sp/s. Units that passed the optogenetic responsiveness test were shown above those that did not, and within each group units were sorted by their optogenetic modulation (400 to 600 ms, trials with light minus trials without light). For display, the color scale was compressed with an inverse hyperbolic sine and saturated at z = 10.

### Face selectivity measurements

Face selectivity was measured from the rapid serial visual presentation experiment described above, which contained 32 face and 78 nonface images. We used this set rather than the ten images of the main experiment because it samples many more exemplars, so selectivity estimated from it reflects the category rather than the particular images shown. Responses were taken from the multiunit activity of each channel, measured 71 to 170 ms after image onset against a baseline of −29 to 70 ms, matching the 200 ms presentation of that experiment.

### Face selectivity index

For each presentation we computed the response as the mean firing rate in the response window minus the mean firing rate in the baseline window, and averaged these responses within each image. Selectivity (*d ’*) was then computed across image means rather than across trials:

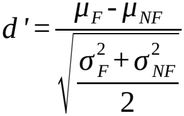

where *μ_F_* and *μ_NF_* are the mean firing rates in response to face (F) and nonface (NF) stimuli, respectively, and *σ_F_*^2^ and *σ_NF_*^2^ are the corresponding variances.

A channel was called face selective if it met three criteria: it was visually responsive, comparing the response and baseline windows (Wilcoxon signed rank test, p < 0.01); its face and nonface image means differed, corrected for the false discovery rate across channels (Wilcoxon rank sum test, q < 0.05); and its d′ exceeded 0.2.

### Optogenetic modulation, PI and ΔPI

For each unit, optogenetic modulation of a set of conditions was defined as the mean firing rate 400 to 600 ms after image onset on trials with light minus the mean rate on trials without light. Modulation was computed separately at each power that passed the inclusion test and then averaged across those powers, pooling trials across images within a set. The perturbability index of each category was its modulation referenced to the no image condition,

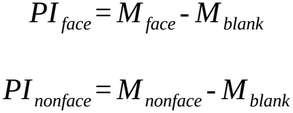

where *M _face_*, *M _nonface_*, and *M _blank_* denote optogenetic modulation during face, nonface, and blank trials, respectively.

The difference in perturbability between face and nonface conditions was then defined as

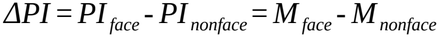

The no image term cancels exactly, so ΔPI is independent of the no image condition and of the trials that estimate it. *PI _face_* and *PI _nonface_* were compared across units with the Wilcoxon signed rank test and with the sign test, which is invariant to any per unit rescaling. The ratio of face to nonface modulation was estimated as

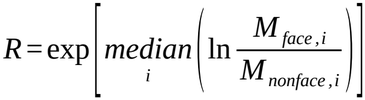

where *i* indexes units whose optogenetic modulation exceeded 2 sp/s in both categories. As a robustness check, the entire analysis was repeated after z-scoring each unit’s firing rate within the analysis window.

### Ceiling controls

Four analyses tested whether reduced perturbability on face trials could reflect saturation of firing.

First, we compared firing rates for face and nonface images on trials without light, in the visual window (50 to 250 ms) and in the optogenetic window (400 to 600 ms), as a paired difference within each unit.

Second, we measured the input output slope of each unit from the lowest to the highest power, separately for the two categories, and expressed it in the unit’s own direction of modulation so that excited and suppressed units could be pooled. Saturation predicts a shallower slope for the condition that already fires higher, so faces were tested against nonfaces one sided.

Third, we defined for each unit an empirical ceiling as the larger of its best visual response without light (50 to 250 ms) and its response to the blank screen at the highest power (400 to 600 ms), that is, a rate the unit was demonstrably able to reach. Every combination of image and power whose driven rate exceeded this ceiling was discarded, ΔPI was recomputed from the surviving combinations, and compared one sided with ΔPI computed from all of them.

Fourth, we estimated for each unit the dependence of modulation on drive, g′, as the slope of a linear regression of optogenetic modulation on the firing rate without light, taken over all eleven visual conditions and all included powers. Because the rate without light enters both variables, noise in its estimate biases g′ toward negative values in every unit; we therefore interpret only the comparison between groups, not the value of g′ itself. g′ was compared between units inside and outside the face patch with a one sided rank sum test.

### Time course and onset latency

For each included unit inside the face patch, we computed the optogenetic modulation at 1 ms resolution, separately for face and nonface trials, as the difference between the mean rate across trials with light at the included powers and the mean rate across trials without light. Traces were smoothed per unit with a Savitzky Golay filter (15 ms window, third order polynomial). The overall modulation was defined as the mean of the two category traces and the time resolved perturbability difference, ΔPI(t), as their difference.

Onsets were measured on the population mean traces. We located the peak of the absolute signal within the stimulation window and required it to exceed three times the standard deviation of the signal in the window preceding stimulation (250 to 395 ms); traces failing this criterion were left undefined. Onset was the first time after light onset at which the signal, oriented to the sign of its peak, reached half of the peak and remained above it for three consecutive milliseconds. The delay of interest was the onset of ΔPI(t) minus the onset of the overall modulation. Its confidence interval was obtained by resampling units with replacement (2000 resamples), recomputing both onsets on each resampled population, and we report the proportion of resamples in which ΔPI did not lag the overall modulation. As an assumption light cross check, face and nonface traces were compared at every millisecond between 250 and 800 ms (Wilcoxon signed rank test across units), and we took the first time after light onset with three consecutive bins at p < 0.05.

### Population properties: faceness and homogeneity

Each recording session samples a local population, and we asked how its composition relates to its perturbability. Within a session we kept units that were visually driven on trials without light (Wilcoxon signed rank test, 71 to 250 ms against −150 to 50 ms, p < 0.001, with a response above baseline) and that had at least five trials per condition; sessions with fewer than five such units were dropped. Each unit’s response to a category was the mean of its image means, so that the three face and seven nonface images carried equal weight per image. A unit is then a point in the plane of face and nonface responses, described by the angle of its response vector relative to the diagonal,

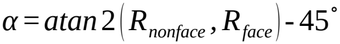

where *R_face_* and *R_nonface_* denote the mean firing rates in response to face and nonface stimuli, respectively, and *atan* 2 is the two-argument arctangent function expressed in degrees. Thus, *α* = 0*^∘^* indicates equal responses to both categories, whereas negative and positive values indicate a preference for faces and nonfaces, respectively.

Faceness was defined as the negative of the median *α* across units within a session, and homogeneity as the negative of the spread of *α*.

Spread was estimated with the Qn estimator of Rousseeuw and Croux.^25^ This estimator was selected before any comparison with ΔPI, on reliability grounds alone: we split the units of each session into random halves 500 times, correlated the two halves across sessions for each of five candidate estimators (scaled median absolute deviation, interquartile range, Qn, 20% trimmed standard deviation, and the fraction of units within 15° of the median), and applied the Spearman Brown correction. Sessions with fewer than eight units were excluded from this analysis.

Session ΔPI was computed over unit and power pairs that passed the optogenetic test, as the mean modulation across face images minus the mean across nonface images, averaged over pairs. Faceness and homogeneity were related to session ΔPI by Spearman correlation, assessed with a permutation test over session labels (10,000 permutations) and checked by leaving out one session at a time.

We additionally fitted each relation by least squares and report the slope in spikes per second per degree. The p value of the slope comes from permuting sessions (10,000 permutations) and its 95% confidence interval from resampling sessions with replacement (5,000 resamples), so that the session remains the unit of inference. Each relation was also fitted by robust regression, and the two slopes compared, to check that no single high leverage session drove the fit.

To ask whether homogeneity carried information beyond faceness, we regressed faceness out of both variables in their raw units, so that the residual axes remain in degrees and spikes per second, and correlated the residuals.

### State space and manifold displacement

We asked whether perturbation moves the population state less when that state lies on a face response, and whether any such difference is specific to the subspace carrying visual information.

Spike trains were smoothed with a Gaussian kernel (σ = 12 ms), and each unit was soft normalized by the range of its mean responses across the ten images plus a constant of 5, so that displacement is expressed in arbitrary units rather than spikes per second. The estimate was repeated over 200 resamples. In each resample the trials without light of every image were split into two halves, A and B.

The visual manifold was estimated from half A. We sampled three face and three nonface images so that the two categories contributed equally, computed each unit’s mean response to each image from 0 to 999 ms, and subtracted the mean across the six images at each time point. This procedure removes the visual transient shared across images while preserving differences between them. We performed principal component analysis (PCA) on the resulting neuron-by-(time × image) matrix. The visual subspace was defined by the leading *k* principal components, where *k* was the smallest number of components explaining at least 85% of the variance. A dimension-matched orthogonal subspace was defined by the subsequent *k* components and used as an estimate of the null space.

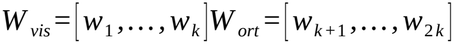

where *w_i_* denotes the *i*th principal component and *W_vis_* and *W_ort_* contain the orthonormal basis vectors of the visual and orthogonal subspaces, respectively.

Displacement was measured on trials that did not contribute to the estimation of the manifold. For each stimulus category and stimulation power, we compared trials with optogenetic stimulation against an equal number of reference trials from half B of the same category. The population displacement vector was computed as

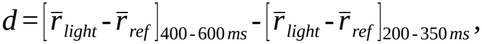

where *r̅_light_* and *r̅_ref_* denote the mean population response vectors on stimulation and reference trials, respectively, averaged over the indicated time windows relative to image onset. The prestimulation window ended at 350 ms to prevent temporal smoothing from introducing the stimulation effect into this window.

Because the norm of a vector estimated from noisy data is biased upward, and because responses to faces were estimated from fewer images and trials, we computed a null displacement vector, *d_null_*, using the same procedure but replacing stimulation trials with a second, disjoint set of reference trials. We then computed the noise-corrected displacement in each subspace as

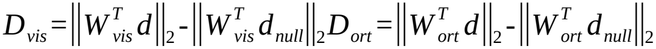

where *D_vis_* and *D_ort_* denote the noise-corrected displacement magnitudes in the visual and orthogonal subspaces, respectively, ||*⋅*||_2_ denotes the Euclidean norm, and superscript *T* denotes matrix transposition.

Each displacement was represented as a two-dimensional vector *A* =( *D_vis_, D_ort_*), with magnitude and angle defined as

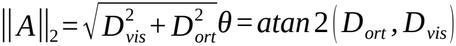

where ||*A*||_2_ denotes the displacement magnitude and *θ* denotes its angle relative to the visual axis. Thus, *θ* = 0*^∘^* indicates displacement confined to the visual subspace, whereas *θ* = 90*^∘^* indicates displacement confined to the orthogonal subspace.

Displacement was estimated separately at each of the three stimulation powers, yielding one face and one nonface vector per power for each session. We excluded session–power combinations in which optogenetic stimulation failed to displace the population state sufficiently beyond chance. For each combination, we pooled face and nonface trials and computed displacement in the full neural space as the Euclidean norm of the difference in mean soft-normalized population activity between trials with and without stimulation, corrected for the prestimulation period (400–600 ms minus 200–350 ms).

Chance-level displacement was estimated by averaging the same quantity over 1,000 random permutations of the stimulation labels. Session–power combinations with displacement less than twice the chance level were excluded. Because this criterion pooled face and nonface trials, it did not explicitly depend on the difference between categories. Only one of 51 session–power combinations was excluded (monkey N, one session inside the face patch at the lowest stimulation power).

Face and nonface values were then compared across these session and power combinations with the Wilcoxon signed rank test, and the comparison was repeated after averaging across powers within each session. Magnitudes were summarized as the geometric mean of the face to nonface ratio and angles as the mean difference. For display, each face and nonface pair was divided by its own mean magnitude, which equalizes perturbation scale across sessions while leaving every angle unchanged. To ask whether the geometry tracked the size of the effect, values were averaged across powers within each session, sessions were ordered by ΔPI and dropped one at a time starting from the weakest, and the ratio and angle difference were recomputed at each step. This sweep is descriptive and intends to display the relationship of the displacement geometry with increasing perturbability effect.

Two sessions at the extremes of the ΔPI ranking are shown individually. For the trajectory and temporal profile panels of these sessions we used a purely descriptive manifold, namely principal component analysis of the condition means without light with twelve components retained and no null subtraction, since these panels are intended for inspection. The displacement geometry panel of the same sessions used the estimator described above.

### Pseudo population and dimension sweep

To test the displacement geometry with larger populations and across dimensionalities, units were pooled across sessions within each group (inside the face patch combined, each monkey inside separately, and outside the face patch). Each session was processed as above with the manifold computed in 10 ms bins, 200 split half assignments of trials were drawn per session, and the same draws of manifold images were used for every group so that all groups were scored on identical image sets. In each of 200 draws, units were resampled with replacement before principal component analysis. The main estimate used a fixed k of 4, and the analysis was repeated for k of 2, 3, 4, 5, 6, 8, 10, 12, 16, 20 and 24; the variance spectrum of the pooled manifold was averaged over 40 draws. Because resampling draws are not independent observations, these results are reported descriptively, as the mean with the 2.5 to 97.5 percentile range and the fraction of draws above zero. Pseudo populations combine units that were never recorded together and therefore contain no noise correlations by construction, so they were used only to characterize the geometry of condition averaged responses.

### Network models (feedforward)

To ask whether a single feedforward stage with a static nonlinearity reproduces the effect, we simulated two populations of units without recurrent connections. Static responses of 200 units to the eleven visual conditions were generated with graded face selectivity. Selectivity was computed for each unit as the difference between its mean face and mean nonface response divided by the standard deviation across visual conditions, and 50 units above the 70th percentile formed the face patch population while 50 units between the 20th and 50th percentiles formed the population outside it. Each unit integrated its input with a time constant of 30 ms at 1 ms resolution, receiving the static visual drive from 0 to 1000 ms and an additive stimulation current from 400 to 600 ms at one of three equally spaced strengths (0.3, 0.6 and 0.9 in arbitrary units), and its rate was obtained by passing the state through an activation function. Trial to trial variability was added as multiplicative Gaussian noise of 2%, responses were rectified, and 100 trials were simulated per condition and power. Simulated data were written in the same format as the recordings and analyzed with the same pipeline.

Two activation functions were compared. The first was a conventional rectifying nonlinearity. The second was a sigmoid,

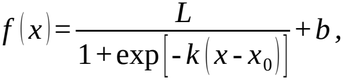

scaled to the perturbation measured in the recordings and placed so that no unit approached saturation. For every unit that met the inclusion criteria, at any recorded site, we computed the optogenetic modulation at each of the three powers, pooling trials across the ten images and expressing it in the unit’s own direction of modulation, and took the slope of that curve from the lowest to the highest power, in spikes per second per power level. Units with a non-positive slope were excluded. The gain was fixed for every model unit by *k ⋅ s* = 0.4, where *s* is the stimulation current per power level, and the midpoint *x*_0_ was placed above the highest state the unit reaches, by three units of 1 / *k*, so that every unit operated on the lower, expansive part of its curve. *L* was then solved per unit so that one power step produced that unit’s measured slope, and *b* was set to its measured firing rate without light in the same window. Each model unit inherited the slope and baseline of a randomly drawn recorded unit.

### Network models (recurrent)

To ask whether recurrence is sufficient to produce the effect, we trained continuous-time recurrent networks of 200 units^66^, comprising 50 face-selective, 50 nonface-selective and 100 neutral units, obeying

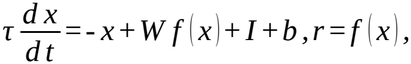

with softplus activation, *τ* = 50 ms, a step of 10 ms and a duration of 1000 ms. Recurrent weights were initialized from a Gaussian with standard deviation 1.2 / √ *N*, and biases and the initial state placed every unit at a baseline rate of 0.1. The stimulus set comprised 100 face and 100 nonface patterns, each generated from twelve latent factors projected onto the 50 units of its category through a random Gaussian matrix and scaled to the range 0.7 to 1.0. A pattern was delivered as constant input to the units of its own category, and the training target was the pattern itself for those units and baseline for all others.

Networks were trained to reach and hold their targets after 150 ms under a loss that ignores errors inside a tolerance band,

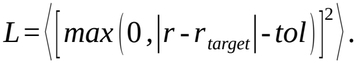

The tolerance was zero everywhere except for the nonface-selective units on nonface trials, where it took one of five values from 0 to 0.16, leaving those units free to settle anywhere within that band of their target and so granting the nonface representation additional degrees of freedom. Training used Adam^67^ (learning rate 5 *×* 10^-3^, weight decay 10^-5^, cosine annealing to 3 *×* 10^-4^) for 1500 epochs with gradient clipping and state noise of 0.25, and ten networks were trained per tolerance level. Networks whose final loss on noiseless input exceeded 0.02 were treated as having failed to converge and excluded.

Stimulation was modelled as a constant current of amplitude 2.0 delivered from 400 to 600 ms to ten units drawn at random from the selective population of the presented stimulus, with an independent draw per stimulus and thirty draws in total. Perturbability was read out from the units that were not stimulated, as the root mean square displacement of their rates from the unperturbed trajectory during stimulation, and ΔPI was the difference between the mean across face and across nonface stimuli. For the state space analysis of the networks we read the held state at 350 ms, obtained a visual basis for each category as the principal components of that state across stimuli explaining 85% of the variance, and decomposed the mean displacement during stimulation into a component inside that basis and the residual magnitude orthogonal to it. Each network contributed one face and one nonface vector in this plane, and |A| and θ were compared across networks exactly as for the recordings.

### Statistics

Unless stated otherwise, tests were two sided with a threshold of 0.05. Paired comparisons used the Wilcoxon signed rank test and, where invariance to per unit scaling mattered, the sign test; independent groups were compared with the Wilcoxon rank sum test and associations with Spearman correlation. One sided tests were used only where an account made a directional prediction, namely the ceiling controls, in which each test was oriented in the direction that saturation requires. Confidence intervals were percentile bootstrap intervals with 10,000 resamples, except where noted (2000 for onset latency, 5000 session resamples for the slopes relating population properties to ΔPI, 2000 for the resampling spread of single session displacement). Permutation tests used 10,000 relabellings. Multiple comparisons across channels in the selectivity analysis were corrected by the false discovery rate.

The unit of inference differs between analyses and is stated with each result: the single unit for perturbability, the ceiling controls and onset latency; the session for the population properties; and the trained network for the recurrent models. Bootstrap or split half draws are never treated as independent observations, and quantities estimated by resampling (the pseudo population displacement and the single session geometry) are reported descriptively with percentile intervals rather than tested. Analyses were performed in MATLAB R2024b, and the network models in Python using PyTorch.

---

**Supplementary Figure 1.**
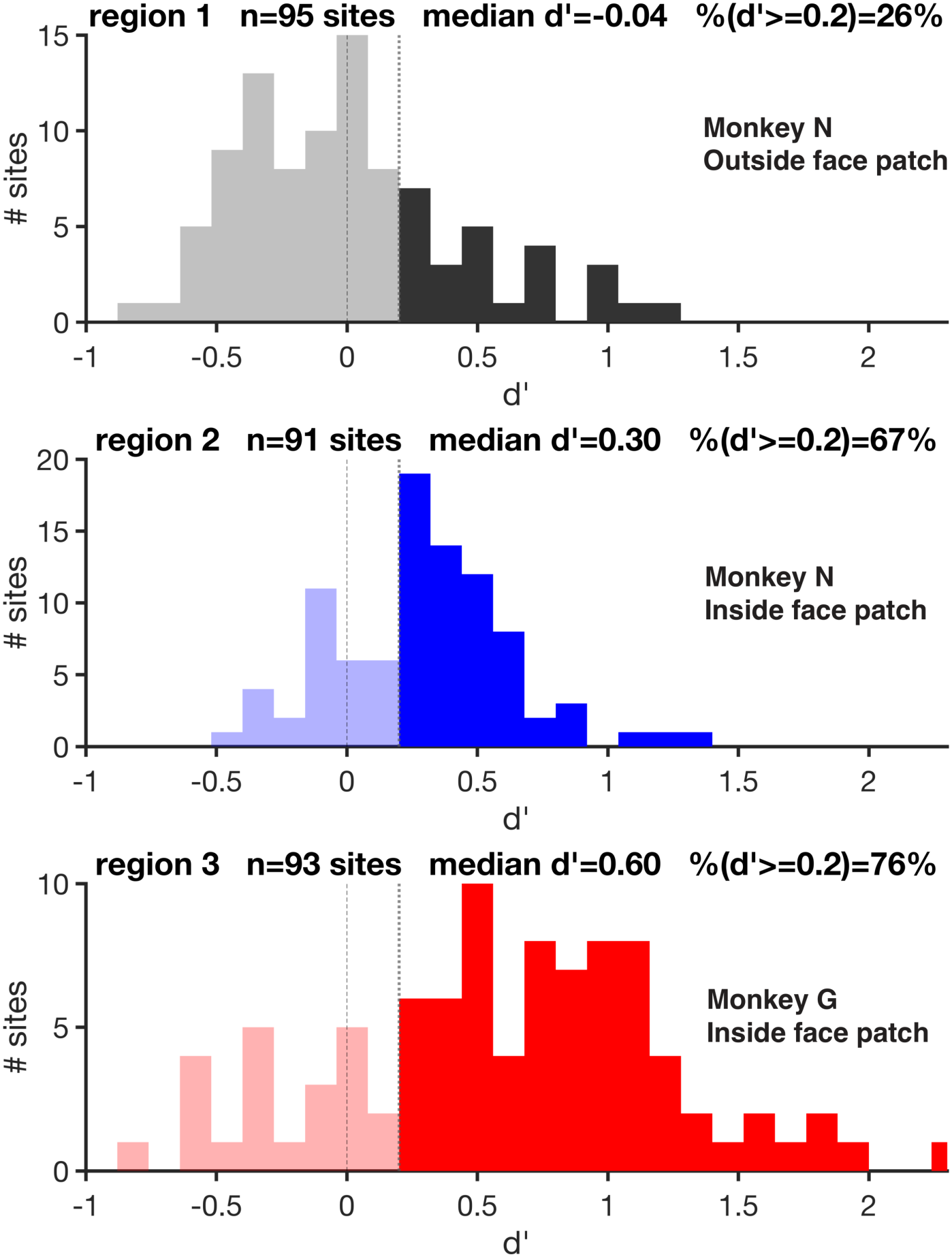
Face Selectivity of the Recorded Sites in Each Region, Related to Figure 1. Distribution of face selectivity (d′) across recorded sites in the three regions: the control region outside the face patches in monkey N (top), the face patch in monkey N (middle) and the face patch in monkey G (bottom). Each site is one recording channel, pooled across sessions, and d′ was computed from its multiunit activity in the visual selectivity experiment, across the image means of 32 face and 78 nonface images (see Methods). Saturated bars, sites reaching the face selectivity criterion of d′ ≥ 0.2; pale bars, sites below it. Dashed line, d′ = 0; dotted line, the criterion d′ = 0.2. The number of sites, the median d′ and the proportion of sites meeting the criterion are given above each panel. Face selectivity was low in the control region and progressively higher in the two face patches, confirming that the stimulated and recorded sites fell inside or outside the face patches as intended.

**Supplementary Figure 2.**
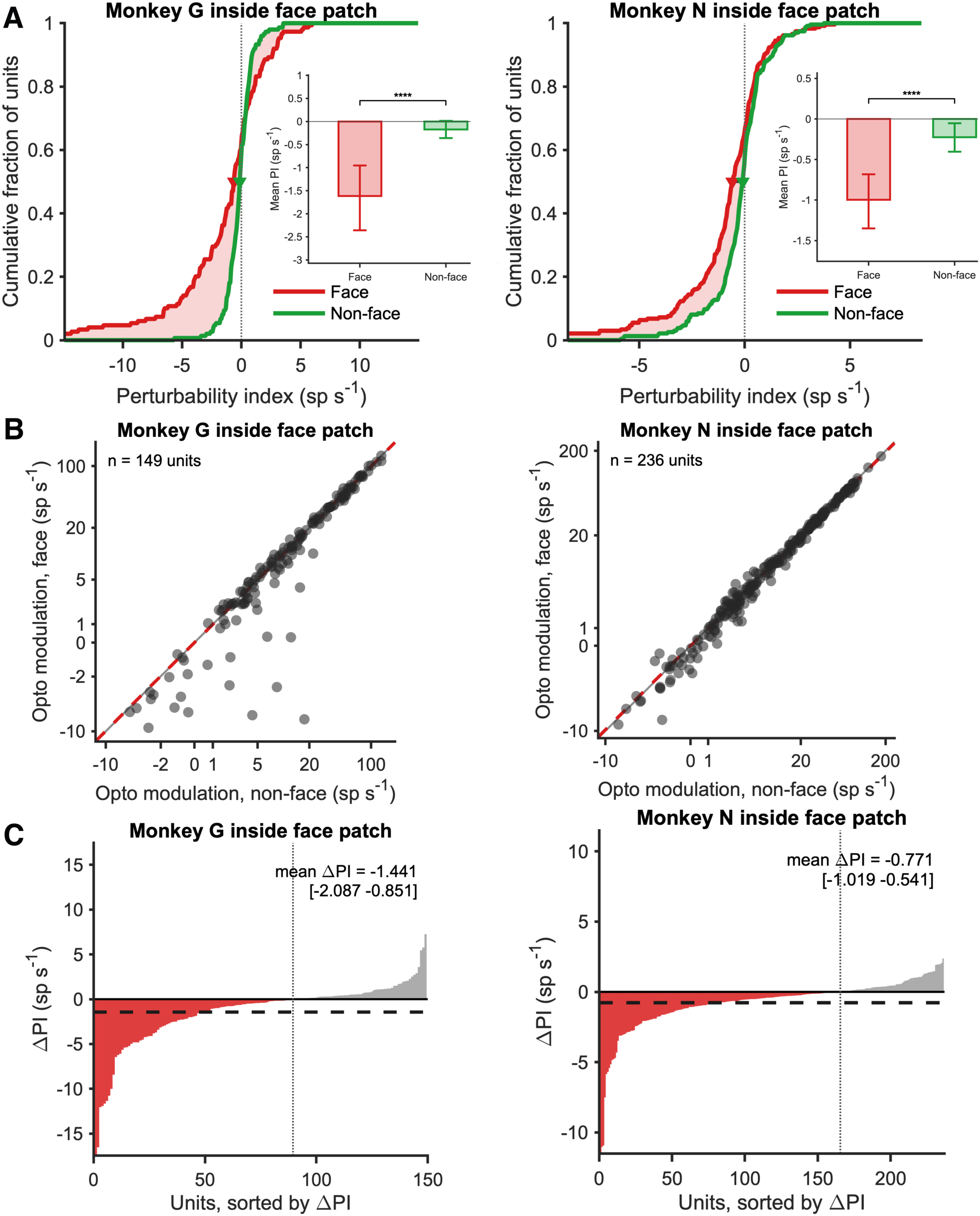
The Perturbability Effect Is Present in Both Monkeys, Related to Figure 2. **(A)** Cumulative distribution of the perturbability index across units inside the face patch, for face (red) and nonface (green), in monkey G (left) and monkey N (right). Arrows mark the medians, and shading marks the difference between the two distributions. Insets, mean perturbability index for each category with its bootstrap confidence interval. Face PI was lower than nonface PI in both animals. **(B)** Optogenetic modulation on face trials against nonface trials for every unit inside the face patch, in monkey G (left, n = 149 units) and monkey N (right, n = 236 units). Axes are scaled with an inverse hyperbolic sine, linear near zero and logarithmic beyond, so that suppressed and strongly modulated units are both visible. Red dashed line, identity. **(C)** ΔPI of every unit, sorted, in monkey G (left) and monkey N (right). Units with negative ΔPI are red and those with positive ΔPI gray; the dashed line is the population mean, given with its bootstrap confidence interval. The effect was present in both animals, but it was weaker in monkey N, consistent with the lower face selectivity of its recorded sites (Supplementary Figure 1).

**Supplementary Figure 3.**
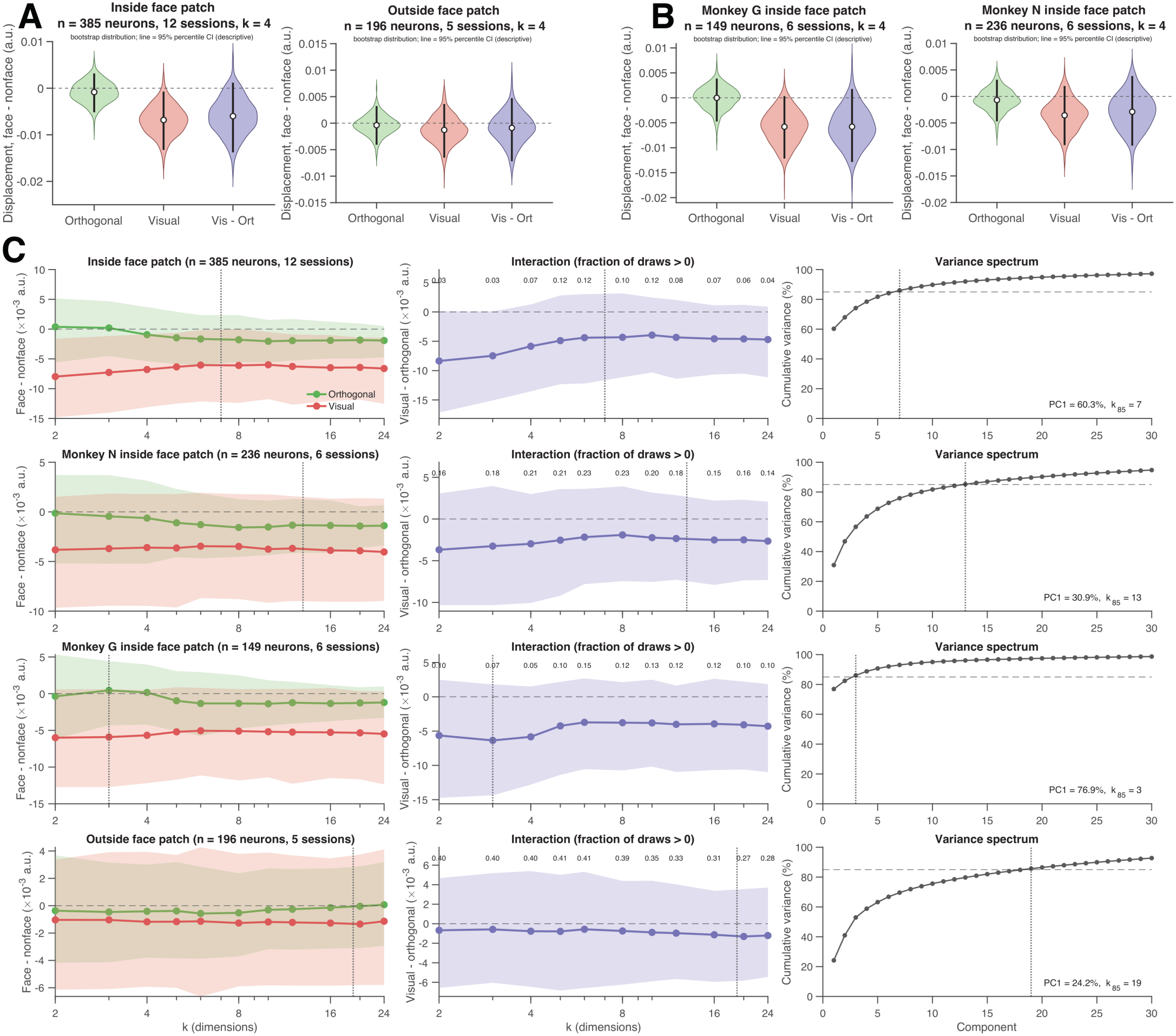
Manifold Displacement in Pseudo Populations and across Dimensionalities, Related to Figure 6. **(A)** Difference in displacement between face and nonface conditions in the orthogonal subspace, the visual subspace, and their difference (Vis − Ort), for neurons pooled across sessions into a pseudo population, inside the face patch (left) and outside it (right). Violins, bootstrap distribution over 200 draws with neurons resampled before PCA; vertical line, 2.5 to 97.5 percentile range; circle, mean. Manifold dimensionality fixed at k = 4. Because resampling draws are not independent observations, these intervals are descriptive rather than tests. **(B)** The same, for each monkey separately inside the face patch. **(C)** The same quantities across manifold dimensionality, for each group. Left, face minus nonface displacement in the visual (red) and orthogonal (green) subspaces as a function of k, with shaded percentile ranges. Middle, the interaction, visual minus orthogonal, with the fraction of draws above zero printed above each k. Right, cumulative variance spectrum of the pooled manifold, with PC1 and the dimensionality reaching 85% given. Dashed line, 85%; dotted line in every panel of the row, that dimensionality. The face minus nonface displacement was concentrated in the visual subspace in both monkeys, whereas outside the face patch the visual and orthogonal curves overlapped and their intervals spanned zero. The effect held across the whole dimension sweep and shrank only at the largest k, where the visual subspace takes in components carrying little visual variance and is thereby diluted with dimensions that belong to the orthogonal subspace. It therefore does not depend on a particular choice of dimensionality or on where the boundary between the two subspaces is drawn.

